# Intraspecific phylogeographic inference of ancient environmental DNA from marine mammals

**DOI:** 10.64898/2026.12.23.776439

**Authors:** Lennart Schreiber, Nicola Alexandra Vogel, Gabriel Renaud, Mikkel Winther Pedersen, Sofia Ribeiro, Eline D. Lorenzen

**Author notes:** Authors contributed equally to the work (Lennart Schreiber, Nicola Alexandra Vogel). Corresponding authors: Lennart Schreiber, Nicola Vogel, Eline Lorenzen.

## Abstract

Ancient environmental DNA is an important source of information on past biodiversity, with the potential to also reveal changes in population diversity and structure through time. Phylogenetic placement of mitochondrial DNA obtained from ancient environmental metagenomes within the known diversity of a species could provide important insights into these spatiotemporal patterns. However, available bioinformatic tools typically require sufficient coverage to reconstruct a consensus sequence and assume a single source, which is rarely the case for ancient environmental DNA. Here, we adapted and benchmarked the pangenome graph-based software *soibean* to place reads in an intraspecific context, and thus move beyond species-level assignments of ancient environmental DNA. We used both simulated and empirical ancient environmental DNA data of several marine mammal species retrieved from marine sediment cores and archaeofaunal middens from Greenland, to evaluate how fragment number, fragment length distribution, and DNA damage affect phylogeographic placement. Our simulations revealed that placement specificity is driven primarily by fragment number, whereas DNA damage and fragment length distribution have only minor effects. The analyses of our empirical samples showed that placement specificity depends strongly on the phylogeographic structure and genetic diversity represented in the reference data. Our findings demonstrate the potential of *soibean* for intraspecific phylogenetic inference from environmental samples, especially for species with extensive and phylogeographically structured reference data.

## Introduction

Ancient environmental DNA is transforming our understanding of spatiotemporal patterns in past ecosystem structure and function. The retrieval of ancient environmental DNA from a variety of substrates, including terrestrial, marine, and lake sediments (Capo et al., 2021; Murchie et al., 2021; Zavala et al., 2021; Zimmermann et al., 2023), enables the study of ecosystems across wide spatial and temporal scales (Dalén et al., 2023). In most applications to date, ancient environmental DNA has been used as a proxy for occurrence, where DNA detection is interpreted as evidence of a species being present at a given place and time in the past (e.g. Armbrecht et al., 2022; Zimmermann et al., 2023). Recent methodological advances have enabled population-level inferences based on ancient environmental DNA, highlighting the potential of utilizing the data to move beyond species occurrence only (Johnson et al., 2026; Lammers et al., 2021; Pedersen et al., 2021; Vernot et al., 2021; Zampirolo et al., 2024).

The ability to make inferences at population level depend on the availability of representative reference data and on the retrieval of DNA reads that cover informative nucleotide positions in the genome (Seersholm et al., 2016; Slon et al., 2017; Vernot et al., 2021). The first successful population-level inferences of mammalian ancient environmental DNA were based on mitochondrial DNA (Seersholm et al., 2016), which is more abundant in cells than nuclear DNA, and for which large databases of reference genomes exist for many large vertebrate species in particular (Hunter, 2006). Since then, mitochondrial, chloroplast, and nuclear DNA from sediments has been used to infer intraspecific phylogenetic placements of humans (Vernot et al., 2021), bears (Ursidae; Johnson et al., 2026; Pedersen et al., 2021), microalgae (Lammers et al., 2021), and domesticated animals (Zampirolo et al., 2024).

The ability to reliably place classified and authenticated ancient environmental DNA reads within a phylogenetic context requires bioinformatics tools that consider the characteristics of ancient environmental DNA: (i) a pool of DNA from many organisms, including genetic material from potentially multiple individuals from the same and from different species (e.g. Anderson-Carpenter et al., 2011); (ii) low coverage and deamination (Dabney et al., 2013); (iii) DNA degradation leading to short DNA fragments (Willerslev & Cooper, 2005).

Two commonly used tools for phylogenetic placement are *pathPhynder* (Martiniano et al., 2022) and BEAST (Bouckaert et al., 2019). However, both approaches assume DNA derives from a single source, typically a fossil specimen. In consequence, neither approach includes a step to estimate the contribution of different sources, which is characteristic of environmental DNA. Further, BEAST relies on the conversion of individual reads into a consensus sequence. When working with mitochondrial DNA from a single individual, consensus sequence calling is crucial for reducing the effects of DNA damage and contamination (Heraclides & Fernández-Domínguez, 2022). This is not applicable to environmental DNA, which comprises genetic material from multiple individuals, and reads carrying rare nucleotide variants potentially represent individuals of distinct populations or species. Therefore, phylogenetic inference based on consensus sequences of environmental DNA may be biased, as all but the most common nucleotide variants in every position of the mitochondrial genome are discarded. A third software, *mixemt* (Vohr et al., 2017), has been applied in an ancient DNA context to identify the presence of multiple mammoth haplotypes in a permafrost sample (Seeber et al., 2024). The software *mixemt* can estimate the contribution of different sources, but has been developed for modern DNA and thus does not explicitly consider DNA damage and ultra low coverage.

The software *soibean* combines mitochondrial pangenome graphs with Bayesian inference to identify the most likely species or subclades contributing to DNA fragments previously assigned to a broader taxonomic group (Vogel et al., 2024). Developed for ancient environmental DNA, it also allows for the identification of multiple contributing sources and estimation of their relative abundances. Pangenome graphs are able to represent the genetic variation of whole populations, and constitute an alternative to linear reference genomes (Eizenga et al., 2020). The inference algorithm behind *soibean* calculates the probability of individual reads deriving from one or several sources (species), while considering sequencing errors, DNA damage, and mutations. The software incorporates mitochondrial pangenome graphs, which are known to reduce biases caused by incomplete reference databases (Martiniano et al., 2022). The *soibean* reference data structure also incorporates reconstructed ancestral states, which may be more similar to the variation seen in ancient environmental DNA data than in contemporary reference genomes. In the published version, *soibean* accepts input files containing mitochondrial DNA assigned to one of 326 arthropodic and tetrapodic taxonomic groups. The software uses Markov Chain Monte Carlo sampling to provide an estimate of the number of contributing sources, and to place the input reads on the most likely branch(es) of a phylogenetic tree. Crucially, *soibean*’s taxonomic specificity can be modified by adapting the input files and pangenome reference graphs, which is explored with an additional pipeline called *soibeanHarvest* (https://github.com/nicolaavogel/soibeanHarvest).

In this study, we tested the ability of *soibean* to place ancient environmental DNA within the known diversity of a species, using simulated and empirical data. We adapted the original *soibean* workflow and compiled reference databases of available mitochondrial genomes for four marine mammal species using *soibeanHarvest*. Thus, rather than using pangenome graphs that consider the diversity at higher taxonomic level (e.g. family), we consider the diversity within species. We created species-specific reference graphs for beluga whale (*Delphnapterus leucas*), bowhead whale (*Balaena mysticetus*), narwhal (*Monodon monoceros*), and harp seal (*Phoca groenlandica*). The availability and geographic coverage of the reference compilations differs across species, and each species displays varying levels of intraspecific diversity and genetic substructuring. After evaluating the performance of the adapted *soibean* workflow for intraspecific placements using simulated ancient DNA, we analysed ancient environmental DNA from five marine sediment cores and three archaeofaunal middens sampled around the coast of Greenland, that ranged from 11,000 to 200 years old (Fig. 1, Table S1). Specifically, we evaluated the role of fragment counts, fragment length distribution, and DNA damage on the specificity of phylogeographic placements, including the ability of correctly identifying source haplogroups. We interpreted the placement of our empirical data – which included samples with relatively high and relatively low target read numbers – in the context of present-day phylogeographic patterns of structure and diversity within each species.

**Fig. 1.**
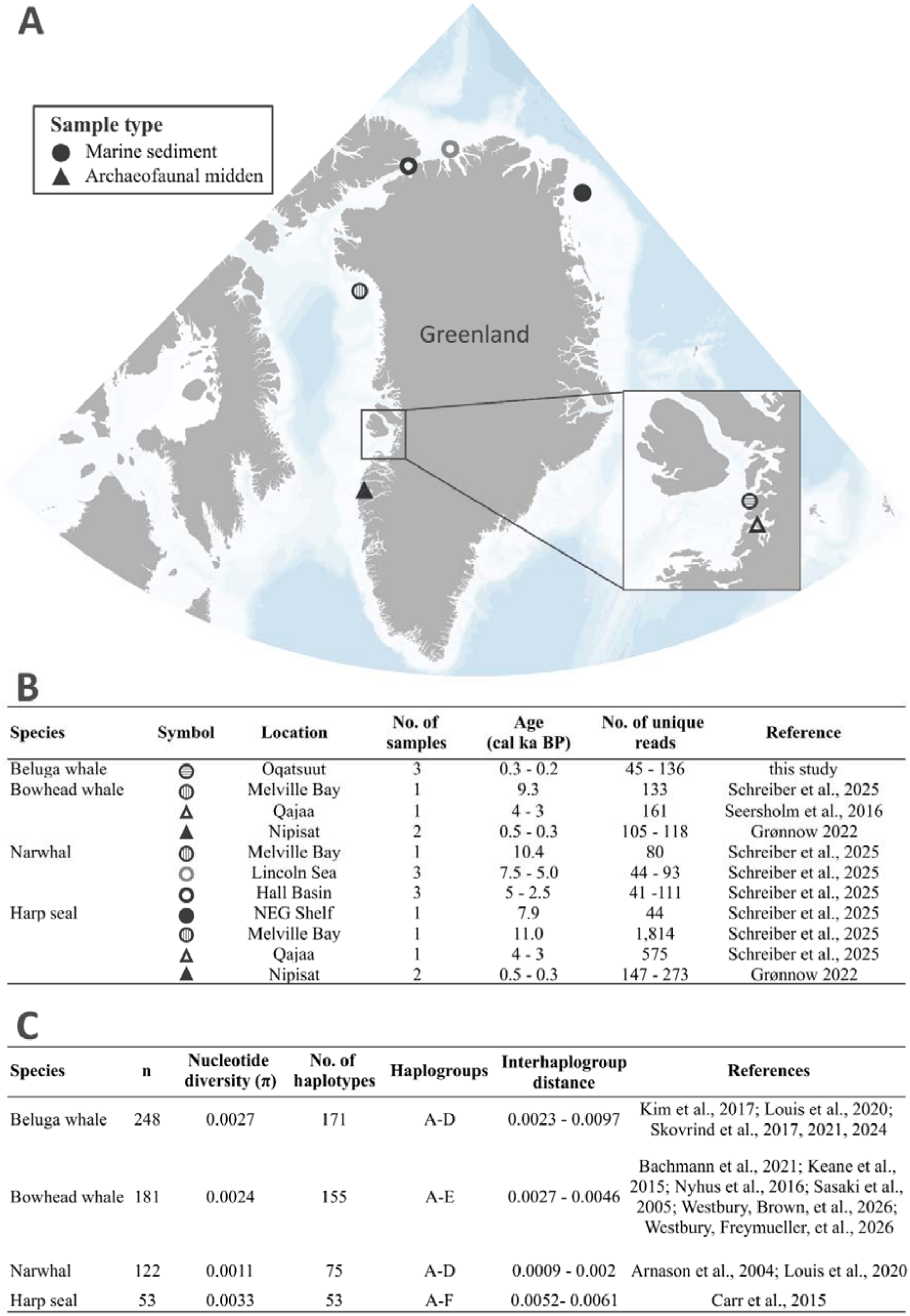
Overview of sample sites and data. **A** Map of Greenland indicating the location of the five marine sediment cores and three archaeofaunal middens (the two adjacent Nipisat middens are represented by the same symbol) from which marine mammal environmental DNA reads were retrieved. **B** Details of the ancient environmental DNA data retrieved across four marine mammal species. **C** Summary of the four marine mammal reference genome panels used.

## Results

The software *soibean* incorporates pangenome graphs, where identical base positions across a set of reference mitochondrial genomes are collapsed into a single node, while positions that differ are represented by separate nodes (Vogel et al., 2024). We tested *soibean*’s specificity of placements in an intraspecific mitogenomic context using simulated DNA. Specifically, we simulated DNA from a single source mitochondrial genome for each of four marine mammal species across different numbers of fragments (n = 50, 100, 500, 1000), fragment length distribution (mean length: 45 bp or 85 bp), and three levels of ancient DNA damage: none, low (5–14% across the last 3 bp), and high (15-30% across the last 3 bp), hereafter referred to as deamination %. In addition, for beluga whales, from which we had the most comprehensive reference data, we tested the effect of simulating DNA from two source mitochondrial genomes using 50, 100, 500, or 1000 fragments per source, and a fragment length distribution and DNA damage level matching our empirical data (mean length: 85 bp; low DNA damage). Finally, we applied the adapted workflow to our empirical ancient environmental DNA data (Fig. 1B, Table S1), using the inferred specificity of the simulations to guide our interpretations. Since each node in the pangenome graph belongs to one or more reference paths, node membership can be translated into tree branches, enabling interpretation of placements in a phylogeographic context.

### Single-source simulations

The phylogenetic placements of our single-source simulations revealed differences in DNA preservation scenarios among the four marine mammal species investigated (Fig. 2). First, we tested the impact of increasing fragment number (n = 50, 100, 500, 1000) on the specificity of inferred phylogenetic placements. For three of the four species (beluga whale, bowhead whale, narwhal), higher fragment numbers improved specificity, as is reflected in shorter mean branch distances between the predicted placement and true source genome. In contrast, simulated harp seal DNA showed no clear trend in mean branch distances with increasing fragment number. Contemporary harp seals comprise six distinct haplogroups (A– F, Fig. 1C); the source genome of our simulated harp seal fragments belonged to haplogroup A, yet with increasing fragment numbers, the proportion of simulated fragments assigned to haplogroup B increased (Table S2).

**Fig. 2.**
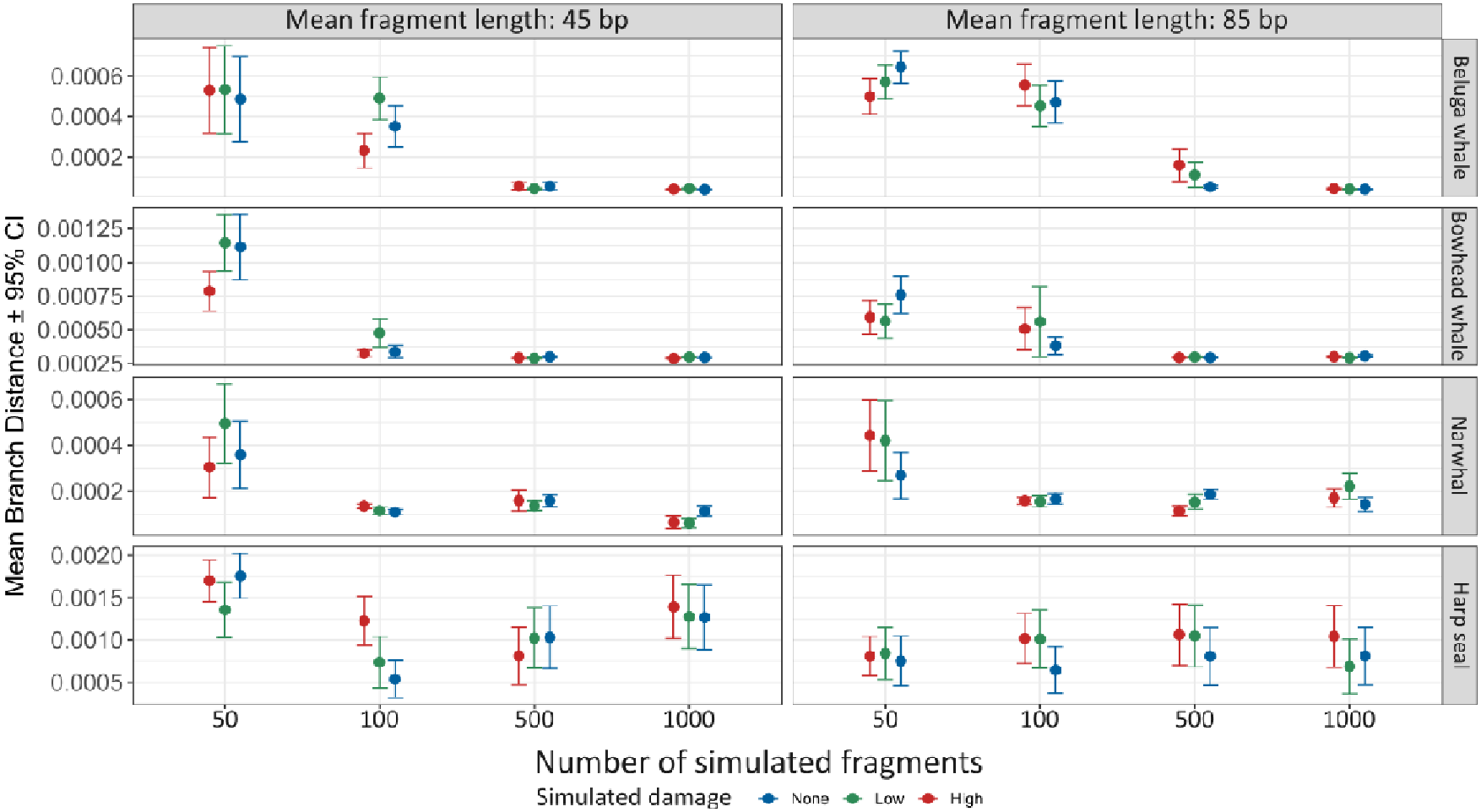
Specificity of phylogenetic placements using simulated marine mammal DNA from a single-source mitochondrial genome. Simulated DNA placement using a fragment length distribution with a median of 45 bp, typical for metagenomic shotgun sequencing, and 85 bp, typical for mitochondrial hybridisation capture. Colours indicate the three levels of simulated DNA damage: ‘none’ refers to no DNA deamination; ‘low’ refers to mean deamination frequencies of 5-14% across the last 3 bp; ‘high’ refers to mean deamination frequencies of ≤30% across the last 3 bp.

To complement mean branch distances with a categorical, phylogeographically interpretable measure of specificity, we additionally evaluated placement accuracy based on whether the predicted haplogroup matched the source haplogroup. For each simulation, the proportion of correct assignments was calculated as the number of accepted placements assigned to the source haplogroup relative to the total number of accepted placements. For simulated beluga whale, bowhead whale, and narwhal DNA, we observed an increasing proportion of placements matching the source haplogroup, as fragment numbers increased (Table S2).

Second, we investigated the role of fragment length by simulating fragments with two different mean lengths; 45 bp as is typical for metagenomic shotgun sequencing, and 85 bp as is typical for reads retrieved by hybridization capture. We found no clear trend in the mean branch distances between the two fragment length distributions (Fig. 2). However, we observed that confidence intervals were less confined across species and DNA damage levels with the shorter fragment length. For 50 simulated fragments, longer, capture-like fragments resulted in a higher proportion of correct haplogroup assignments than shorter, shotgun-like fragments for beluga whale, bowhead whale, and narwhal across all damage scenarios (Table S2). Depending on the damage scenario, which we discuss separately below, the proportion of correct haplogroup assignments increased from 0.68–0.77 to 0.96–1.00 in beluga whale, from 0.89–1.00 to 0.92–1.00 in bowhead whale, and from 0.43–0.66 to 0.73–0.77 in narwhal. When 100 or more fragments were simulated, the proportion of correctly assigned haplogroups was consistent between the two fragment length distributions for beluga whale, bowhead whale, and narwhal. Harp seal showed no consistent relationship between fragment length distribution, fragment number, and the proportion of correct assignments (Table S2).

We further evaluated the impact of DNA damage on phylogenetic placements using three simulated DNA damage levels. Our findings indicate no clear effect of DNA damage on mean branch distances between the predicted placement and true source genome (Fig. 2). However, the proportion of correctly predicted haplogroups increased under the no- and low-damage scenarios for the 85-bp fragment length distribution and higher fragment numbers (Table S2). This effect was most pronounced with lower fragment number (n = 50, n = 100), while prediction proportions at higher fragment number (n = 500, n = 1000) did not differ between damage scenarios.

### Two-source simulations

One key feature of *soibean* is its ability to estimate the number of contributing sources to an ancient environmental DNA sample, and to quantify their relative proportions (Vogel et al., 2024). *soibean*’s diagnostic for determining multiple sources is based on the assumption that the adequacy of a one-source versus a multi-source model can be inferred from changes in log-likelihood values. For our single-source simulations, we observed equally high log-likelihood values for multiple sources, resulting in placements across several branches, especially for lower fragment numbers (e.g. n = 50; Fig. 3A). With sufficiently high fragment numbers (e.g. n = 1,000), *soibean*’s log-likelihood estimates for the correct source increase, and placements become limited to a single branch (Fig. 3B).

**Fig. 3.**
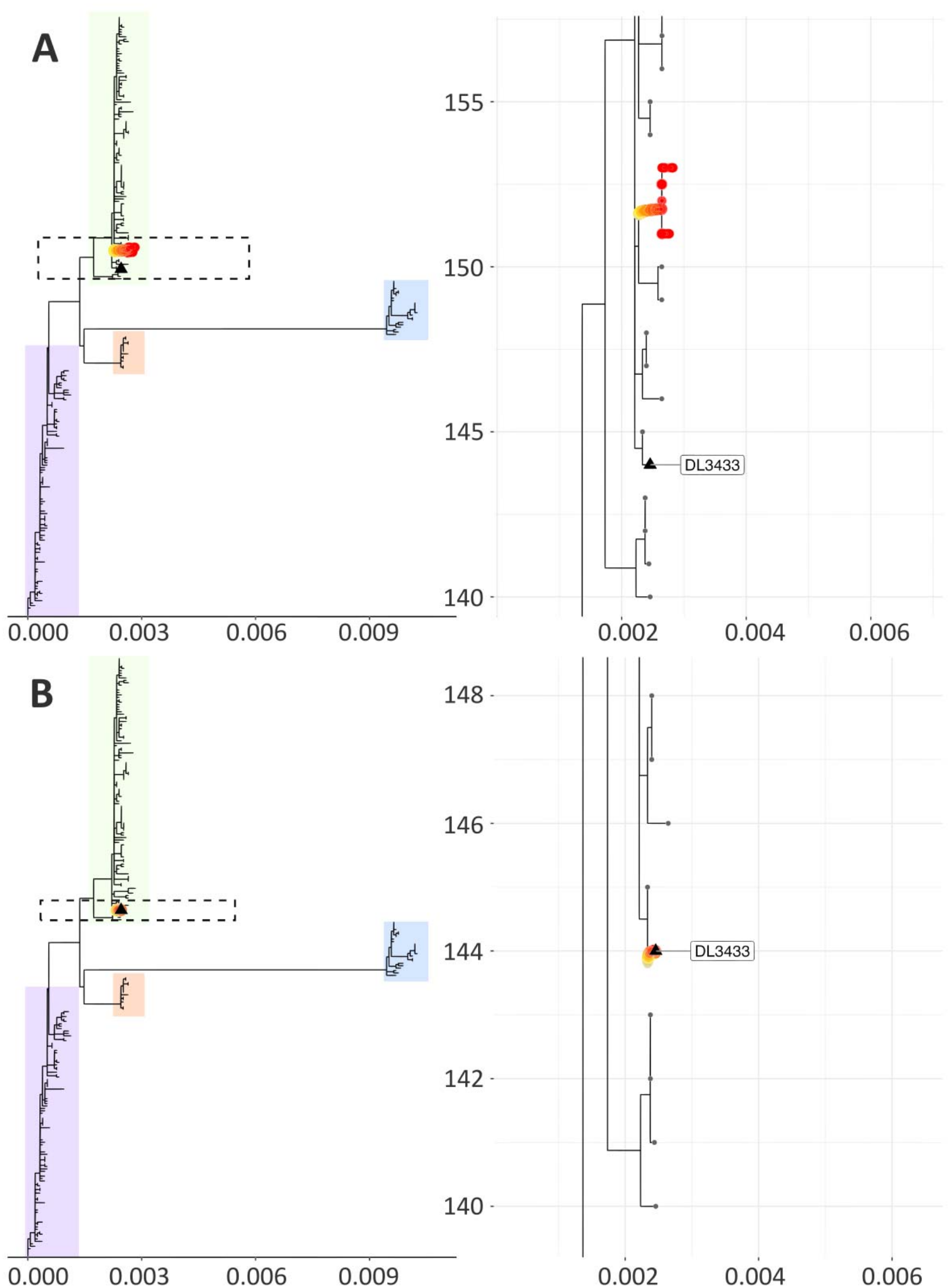
Phylogenetic placements using simulated beluga whale DNA. We simulated **A** 50 fragments or **B** 1000 fragments from a single-source mitochondrial genome (DL3433) represented by a black triangle. Plots on the left show the full tree with reference genomes belonging to haplogroup A (blue), B (orange), C (green), and D (purple); plots on the right show the zoomed-in portion indicated by a dashed rectangle. The yellow-to-red shaded dots show the placement prediction from *soibean*. In **A**, with 50 simulated fragments, we land at a different representative genome from the same haplogroup as the source genome. In **B**, with 1000 simulated fragments, we are able to correctly predict the original source genome.

We simulated a two-source beluga whale DNA sample and assessed *soibean*’s maximum log-likelihood values across a model of two or more sources. However, we did not observe any significant increase in log-likelihood values for the two-source beluga whale DNA sample when examining *soibean*’s diagnostic files for higher numbers of sources (source parameter k > 1). We nonetheless investigated whether the two contributing sources from different haplogroups (beluga whale haplogroups A and B) could be identified in the two-source simulations across different fragment numbers (n = 50, 100, 500, 1000 fragments per source), running *soibean* with one source (k = 1) and two sources (k = 2). For k = 1, *soibean* exclusively predicted the ancestral branch of haplogroup A, regardless of fragment number (Fig. S1A, Table S3). For k=2, *soibean*’s placements were distributed across multiple branches of haplogroups A and B, but also included branches of the neighbouring haplogroup D (Fig. S1B). With increasing fragment numbers, placements included fewer branches within haplogroups A and B, but individual placements in haplogroup D persisted even with 1,000 and 2,000 total simulated fragments (Table S3).

### Empirical data

Of the four main haplogroups (A–D) within contemporary beluga whales, all three beluga whale environmental DNA samples were placed in haplogroup C (Fig. 4). Haplogroup C is differentiated by a mean pairwise genetic distance of 0.0023 to haplogroups B and D, and 0.0096 to haplogroup A (Fig. S5). Mean pairwise genetic distances between haplogroups were calculated by extracting the phylogenetic distance between each pair of reference genomes from the maximum-likelihood tree, grouping the reference genomes by haplogroup, and calculating the mean distance for each haplogroup pair. For the oldest environmental sample (n = 53; mean length: 75 bp; deamination %: 0%, corresponding to the ‘none’ DNA damage profile used for the benchmarking of simulated data) was placed on a single tip in haplogroup C (Fig. 4B), which corresponds to a beluga whale from Grise Fiord, Ellesmere Island, Canada (DL0763) that is differentiated by at least five nucleotide positions from the other haplogroup C genomes.

**Fig. 4.**
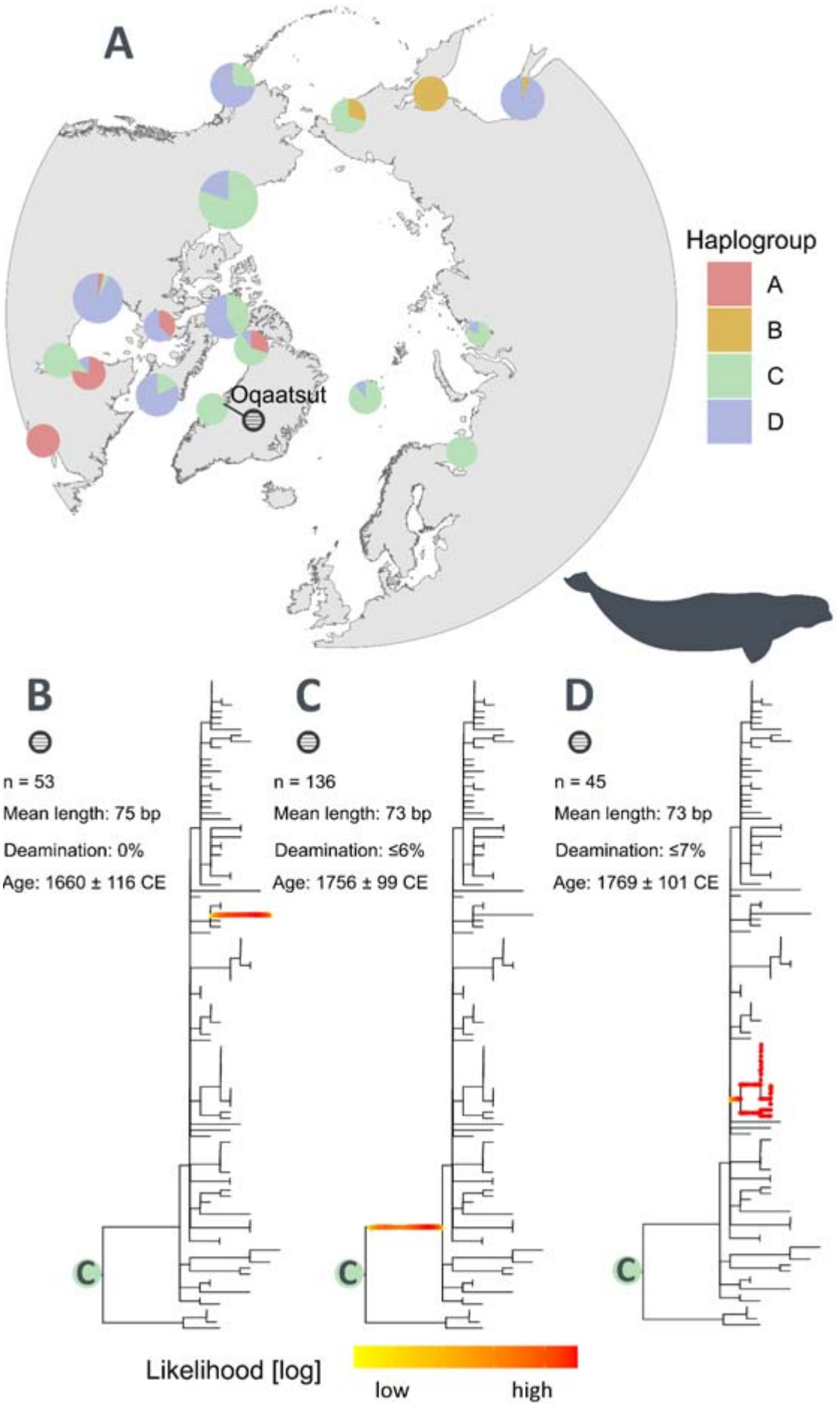
Phylogeography of the beluga whale reference genomes and placement of environmental beluga whale DNA. **A** Map showing the geographic distribution of the four major haplogroups found among 248 contemporary and historic beluga whales from Skovrind et al. 2021, 2024. The size of each pie chart indicates the relative sample size at each locality. Beluga whales have a mitochondrial nucleotide diversity (π) of 0.0027, while the genetic distance between haplogroups ranges from 0.0023 to 0.0097. The locality of the beluga whale environmental samples is indicated on the map. **B-D** Phylogenetic placement of environmental beluga whale DNA from a sediment core from Oqatsuut; to improve visibility, only haplogroup C is shown. Beluga whale silhouette credit: Anna Bang Kvorning.

The environmental sample with the highest number of beluga whale reads (n = 136; mean length: 73 bp; deamination %: ≤6%, corresponding to the ‘low’ DNA damage profile used for the benchmarking of simulated data), was placed on a branch ancestral to all of haplogroup C (Fig. 4C) to the exclusion of four reference genomes that are differentiated at six nucleotide positions from the remaining haplogroup C genomes, and are from Cook Inlet, Alaska (SAMN12238539, DL0231, DL0233) and Qeqertarsuaq, West Greenland (DL7651).

The environmental beluga whale sample with the lowest number of reads (n = 45; mean length: 73 bp; deamination %: ≤7%) was placed on a number of closely related tips and branches in the phylogeny, corresponding to four haplotypes that are differentiated by a maximum of six nucleotide positions (Fig 4D). This branch includes 13 reference genomes from Grise Fiord (DL0755), James Bay (all 10 individuals), Nastapoka River (DL0841), and Qeqertarsuaq (KY888944.1).

For bowhead whales, we describe our phylogenetic placements in the context of five main haplogroups (A–E), inferred from contemporary and historic samples covering the four recognised bowhead whale stocks (Baird & Bickham, 2021). All four environmental samples were placed on a single branch in haplogroup E (Fig. 5B–E) and assigned to a 4,000-year old bowhead whale from Svalbard (SV_23747). This reference differs from all other bowhead whale mitogenomes at eleven nucleotide positions at which all other sequences share the same nucleotide. Within haplogroup E, SV_23747 differed from the other mitogenomes at 13 to 26 sites. The mean pairwise genetic distance among reference genomes within haplogroup E is 0.0017, while mean pairwise genetic distances from haplogroup E to haplogroups A–D are 0.0027–0.0046 (Fig. S6). The four empirical samples originate from a marine sediment core and three archaeofaunal middens, with similar read numbers (105–161), fragment length distribution (64–77 bp), and low-to-high mean deamination frequencies (≤3%–≤11%), albeit the samples from Melville Bay and Qajaa are much older (9.3 ± 0.8 cal ka BP; 4–3 cal ka BP, respectively) than the samples from Nipisat (1485–1635 CE; 1710–1730 CE) (Table S1).

**Fig. 5.**
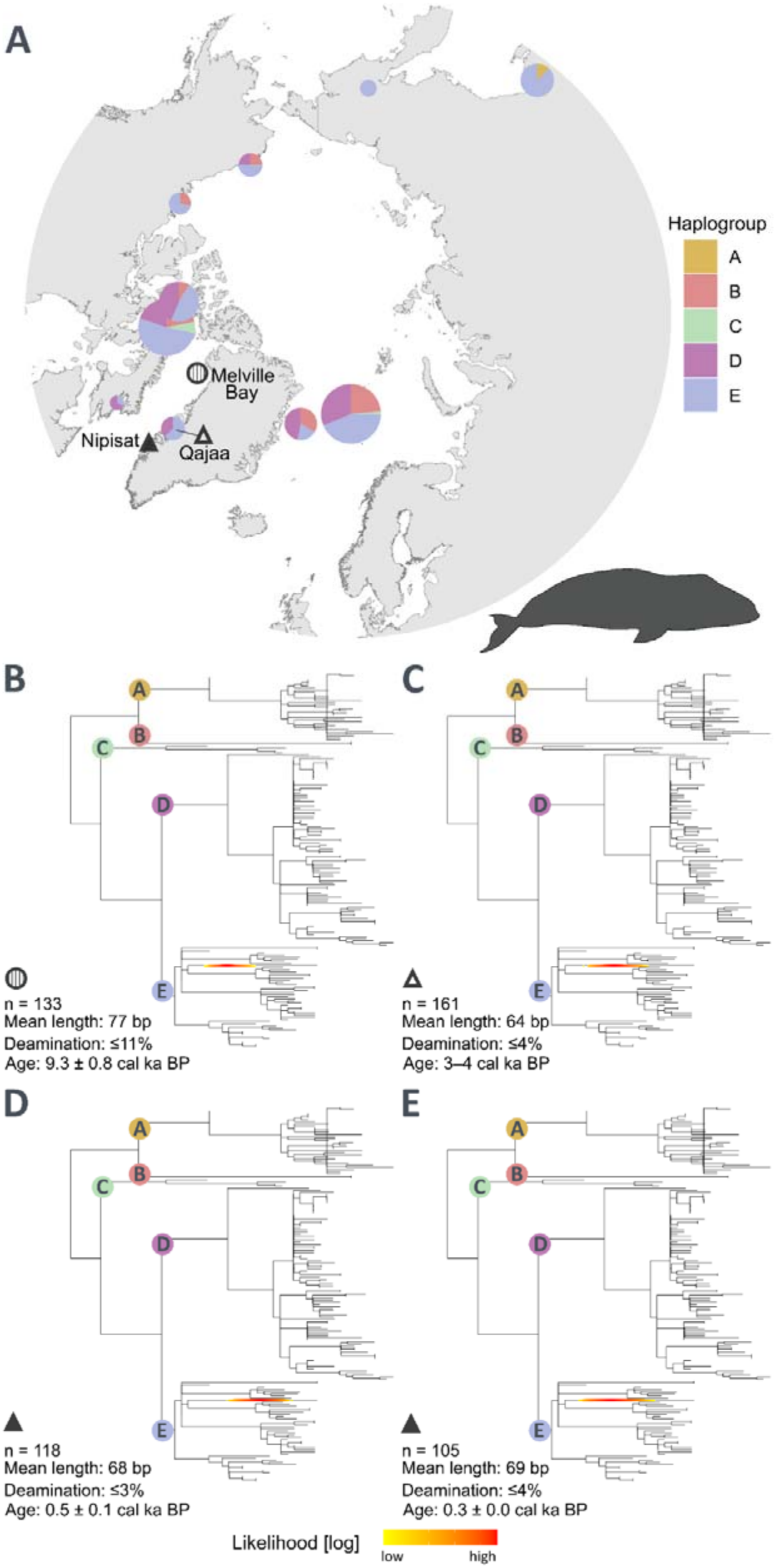
Phylogeography of the bowhead whale reference genomes and placement of environmental bowhead whale DNA. **A** Map showing the geographic distribution of the five major haplogroups found among 181 contemporary, historic, and ancient bowhead whales from Bachmann et al., 2021; Keane et al., 2015; Nyhus et al., 2016; Sasaki et al., 2005; Westbury, Brown, et al., 2026; Westbury, Freymueller, et al., 2026. The size of each pie chart indicates the relative sample size at each locality. Bowhead whales have a mitochondrial nucleotide diversity (π) of 0.0024, while the genetic distance between haplogroups ranges from 0.0027 to 0.0046. The locality of the bowhead whale environmental samples is indicated on the map. **B-E** Phylogenetic placement of environmental bowhead whale DNA reads from Melville Bay, Qajaa, and Nipisat. Bowhead whale silhouette credit: Anna Bang Kvorning.

For narwhals, we analysed seven environmental samples from three marine sediment cores, that ranged in age from 10.4–2.5 cal ka BP (Fig. 1, Table S1). Contemporary narwhals comprise four haplogroups (A–D) that are differentiated by mean pairwise genetic distances of 0.0009–0.002 (Fig. S7). The Melville Bay narwhal sample (n = 80; mean length: 73 bp; deamination %: ≤4%) was placed on a branch within haplogroup A (Fig. 6B), ancestral to four individuals representing two haplotypes that differ at one site (CGG_1_017261, CGG_1_017263, CGG_1_017265, CGG_1_017284). For the narwhal samples from the Lincoln Sea, the oldest sample (n = 60; mean length: 47 bp; deamination %: ≤5%) was placed on a branch ancestral to haplogroups C and D (Fig. 6C), while the two younger samples (n = 44 & 93; mean lengths: 46 & 50 bp; mean deamination frequencies over the last 3 bp: 0%, corresponding to the ‘none’ DNA damage profile used for the benchmarking of simulated data) were placed on branches spanning all four major haplogroups (Fig. 6D, E). The oldest sample from Hall Basin (n = 111; mean length: 48 bp; deamination %: ≤5%) was placed on one branch only, but the branch is ancestral to all four major haplogroups (Fig. 6F). Another Hall Basin sample (n = 70; mean length: 48 bp; deamination %: ≤4%) was placed on a branch ancestral to three individuals (Fig. 6G), which are differentiated by at most three variable sites (CGG_1_017187, CGG_1_017191, CGG_1_017223). The youngest sample from Hall Basin (n = 41; mean length: 47 bp; deamination %: ≤4%) was placed on branches comprising all four haplogroups (Fig. 6H).

**Fig. 6.**
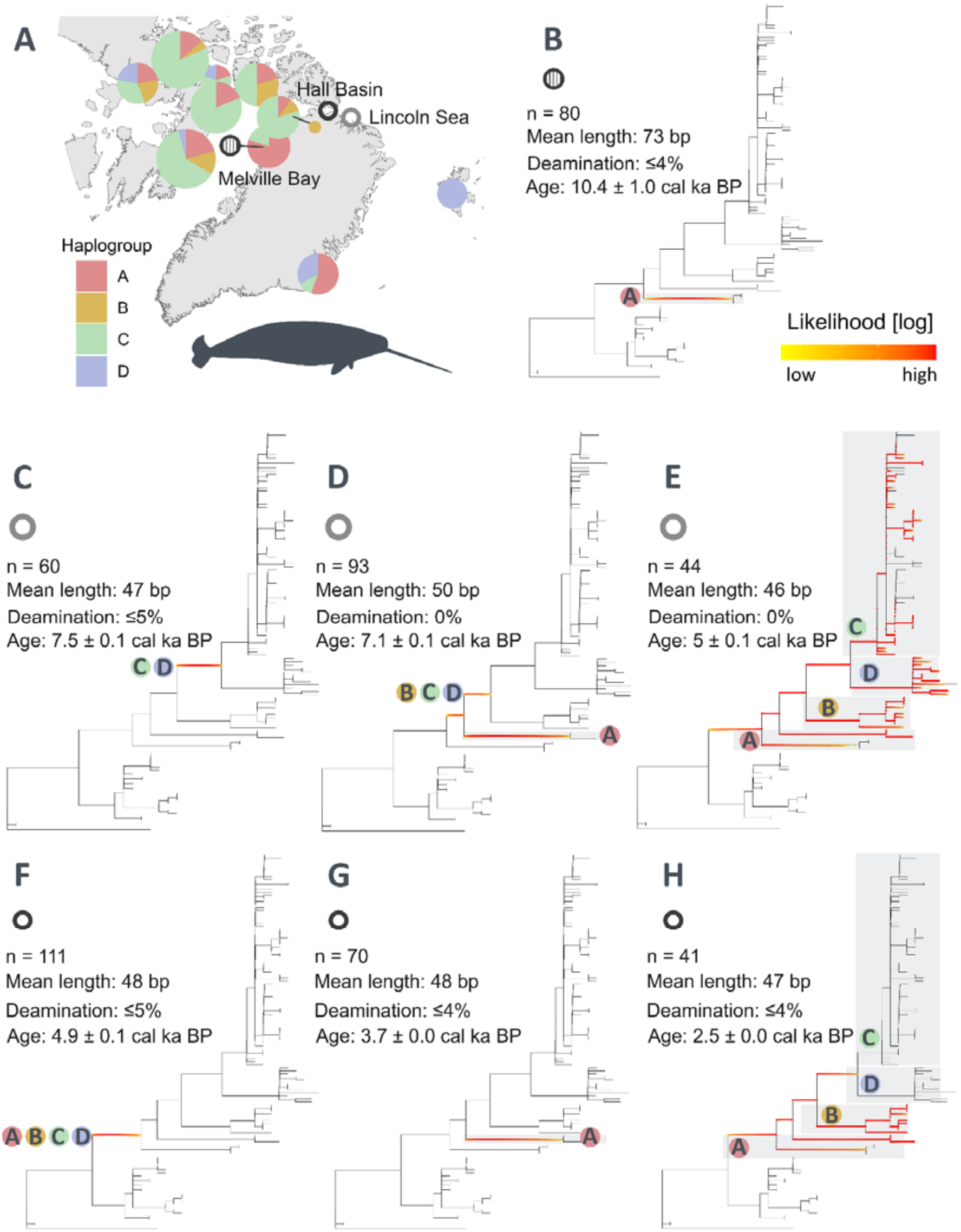
Phylogeography of the narwhal reference genomes and placement of environmental narwhal DNA. **A** Map showing the geographic distribution of the four major haplogroups found among 122 contemporary narwhals that represent 11 management stocks from Louis et al. 2021 and Arnason et al., 2004. The size of each pie chart indicates the relative sample size at each locality. Narwhals have a mitochondrial nucleotide diversity (π) of 0.0011, while the genetic distance between haplogroups ranges from 0.0009 to 0.002. The locality of the narwhal environmental samples is indicated on the map. **B-H** Phylogenetic placement of environmental narwhal DNA from Melville Bay, Lincoln Sea, and Hall Basin. Narwhal silhouette credit: Anna Bang Kvorning.

For harp seals, we analysed five environmental samples from two marine cores and two archaeofaunal middens, which ranged in age from 11–0.3 cal ka BP (Figs. 1, S4). Contemporary harp seals comprise seven haplogroups (A–F) that are differentiated by mean genetic distances of 0.0052–0.0061 (Fig. S8). The Melville Bay harp seal sample with the highest number of reads in our dataset (n = 1,814; mean length: 84 bp; deamination %: ≤14%) was placed on a branch ancestral to haplogroups D–F (Fig. S4B). The sample from Qajaa (n = 575; mean length: 61 bp; deamination %: ≤9%) was placed on the same branch as the Melville Bay sample (Fig. S4D). Haplogroups D–F include reference genomes of individuals from three out of four contemporary harp seal populations (Carr et al., 2015; Fig. S4A). In contrast, the harp seal environmental sample from North-East Greenland shelf (n = 44; mean length: 51 bp; deamination %: ≤17%, corresponding to the ‘high’ DNA damage profile used for the benchmarking of simulated data), was placed on a node branch and two tip branches in haplogroup F – corresponding to individuals KP942531 and KP942535 from the White Sea population (Carr et al., 2015) – that are differentiated by 26 nucleotide positions from the rest of the reference panel (Fig. S4C). The older sample from Nipisat (n = 147; mean length: 60 bp; deamination %: ≤7%) was placed on a branch ancestral to haplogroups B–F (Fig. S4E). The younger sample (n = 273; mean length: 72 bp; deamination %: ≤1%) was placed on a single branch within haplogroup A (Fig. S4F); the branch comprises seven individuals, of which six are part of the Newfoundland and Labrador ice front population (KP942548, KP942550, KP942564, KP942566, KP942567, KP942570), and one (KP942560) is part of the Southern Gulf population (Carr et al., 2015; Fig S4A).

## Discussion

Using simulated DNA and ancient environmental DNA retrieved from marine sediments and archaeofaunal middens, we evaluated the potential of adapting *soibean’*s workflow to perform intraspecific phylogenetic placements. We observed notable differences in the specificity and sensitivity of placements when simulating DNA with varying levels of DNA quality and quantity. Taking into consideration the observed specificity of the respective simulations, we evaluated the phylogenetic placements of ancient environmental DNA of four marine mammal species (beluga whale, bowhead whale, narwhal, harp seal) sampled from sites around the coast of Greenland within the context of each species’ present-day phylogeography.

### Evaluating *soibean*’s potential for intraspecific placements with simulated DNA

Our benchmarking of the adapted *soibean* workflow using simulated DNA with varying levels of DNA quality and quantity revealed that fragment number has a strong impact on placement specificity, while DNA damage and fragment length distribution only have a limited effect. All three parameters are indicators of DNA preservation, and to some extent depend on the approach used to retrieve DNA from environmental samples. DNA deamination (DNA damage) typically only accumulates at the end of the DNA reads (Dabney et al., 2013), and the likelihood function underlying *soibean*’s predictions specifically models the probability of each base being the result of DNA deamination (Vogel et al., 2024). The observed absence of a clear impact of DNA deamination on prediction specificities confirms the effectiveness of *soibean*.

Further, we observed that fragment length distribution had a detectable but low effect on prediction specificity, while the number of simulated fragments had the most notable effect. Both fragment length distribution and fragment number correlate with sequencing effort. More target reads increase the likelihood of fragments covering nucleotide positions specific to a given reference genome. As the number of reference-specific nucleotide positions in *soibean*’s input increases, predictions become more robust, both within and among haplogroups. In general, higher genetic diversity in the reference panel increases the number of signature nodes in the pangenome graph, which also means that on average, fewer nodes are shared between any given set of reference paths. This is critical for *soibean*’s likelihood calculation, because it allows reads to map to nodes in the graph with high probability for one (or few) reference(s) and lower probability for the remaining reference paths (Vogel et al., 2024).

The amount of genetic variation represented in the reference data, which depends on intraspecific diversity, differed among the four species for which we simulated DNA. In general, we expected simulations for species with higher genetic diversity (beluga whale, bowhead whale, harp seal) to produce more accurate placements than simulations for narwhals, which are characterized by low genetic diversity. For beluga and bowhead whale DNA, we indeed observed increased prediction specificity with increasing numbers of simulated fragments and higher mean length, reflecting the greater amount of mitochondrial sequence information available for placement.

In contrast, the prediction specificity for simulated harp seal DNA did not increase with higher fragment number, and remained largely insensitive to the other simulation parameters (fragment length and deamination). This may be due to the absence of the control region in the mitochondrial reference genomes of the harp seal. The control region is a high-mutation rate genomic region that holds the majority of a species’ genetic variation and has been used extensively to infer population structure prior to the advent of whole mitogenome analysis (e.g. Alter et al., 2012). However, the calculated genetic diversity of harp seals is relatively high (π = 0.0033), even without the control region. When constructing the species-specific pangenome graphs, we incorporated a step to reconstruct ancestral nodes, and the quality of this reconstruction depends on the representation of diversity in the reference data (Salisbury & Kim, 2001). The reconstructed ancestral nodes and corresponding overall quality of the pangenome graph may be lower in harp seals, as the reference panel of the species is considerably smaller (n=53), in addition to lacking the control region.

To further investigate the reduced prediction specificity observed for harp seals, we assessed the species’ graph-topological and phylogenetic structure. We found that harp seal references comprised two major clusters characterised by high divergence, but relatively limited within-cluster structure. We also observed that for the single-source simulations, a single genome belonging to haplogroup B (and part of the same cluster as the true source genome) attracted the majority of incorrect placements, thereby substantially reducing overall prediction specificity. Increasing the fragment number did not improve placement specificity within haplogroup B. This further highlights that the pattern of genetic variation within the pangenome graph is important for enabling accurate placements.

The prediction specificity of simulated narwhal DNA showed little difference between the two fragment length distributions and DNA damage, but clear improvement when simulating ≥100 fragments. However, in contrast to simulated beluga and bowhead whale DNA, the prediction specificity plateaued at 100 or more fragments. The relatively low diversity of narwhals (π = 0.0011) results in fewer and more commonly shared nodes in the pangenome graph.

When visualizing the results of several simulations, we observed that placements were not always restricted to a single path in the phylogenetic tree. This visual representation of uncertainty is a result of *soibean*’s algorithm, where every accepted probabilistic sampling move is displayed (Vogel et al., 2024). This is not equivalent to an outcome where two or more sources contribute to the sample, and where the respective subset of fragments within each sample has high placement probability on distinct paths of the phylogenetic tree. Rather, single-source placements across multiple branches indicate that likelihood estimations for the same set of fragments are equally high for multiple paths. In addition, the placement of fragments on an ancestral node does not necessarily reflect more ancestral versions of a reference genome in this context, but enables the algorithm to locate the fragments on a path, for which the likelihood estimations of all derived paths are equally high, thus resembling the function of a lowest-common-ancestor (LCA) algorithm (Bender et al., 2005).

### Determining several sources

To assess how samples with more than one contributing source influence *soibean*’s performance, we performed a two-source simulation using beluga whale simulated DNA. When examining the resulting diagnostic files, we observed that the differences in log-likelihoods between a single source or two sources were too small to reliably assess the number of contributing sources. We simulated data from two haplogroups (A and B) that differ by a minimum of 137 nucleotide positions. When visualizing placements of increasing simulated fragment number, we observed persistent placements on a branch ancestral to haplogroup A for the single-source assumption, and placements across multiple branches within haplogroups A and B for the two-source assumption.

The calculation of log-likelihoods is strongly influenced by the amount of genetic variation represented in the reference data and the presence of unsupported paths in the graph. Low levels of genetic diversity in the reference panel result in the majority of paths in the pangenome graph being shared, while low numbers of input fragments decrease the probability of recovering fragments covering variable positions. When moving from the identification of distinct species to the identification of individual haplogroups within species, the level of genetic diversity decreases notably. For example, Vogel et al. (2024) assessed *soibean*’s ability to differentiate different species of the subfamily Phocinae. This subfamily has a nucleotide diversity of 0.047, and is more than an order of magnitude more diverse than the compiled reference genomes of the four species presented here (π = 0.0011–0.0033). In addition, testing of the original *soibean* workflow with simulated DNA of two subspecies of the Asian black bear (*Ursus thibetanus*) revealed that a higher fragment number is needed to differentiate closely related sources (Vogel et al., 2024).

We thus expected higher fragment numbers to also improve the identification of more than one source for the adapted workflow, and we indeed observed relatively accurate placements for the highest number of simulated fragments (n = 1,000 per source). This indicates that the identification of multiple sources from different haplogroups is in principle possible, if enough fragments covering reference-specific nucleotide positions are available.

Increasing the number of reads retrieved from an ancient environmental sample depends on preservation and in part on laboratory processing, and thus may not be possible or feasible. Our empirical data were obtained by combining a DNA extraction protocol specifically optimised for sediments (Epp et al., 2019), with single-stranded or double-stranded library build protocols optimised for ancient DNA (Kapp et al., 2021; Meyer & Kircher, 2010), and hybridization capture to specifically increase the number of mitochondrial DNA reads of target marine mammals (Schreiber et al., 2025).

In an additional effort to account for different levels of genetic diversity within the reference datasets, we tested adapting *soibean*’s likelihood model. Crucially, the model penalises reference paths that a read or a set of reads do not map to (“unsupported” paths). Similarly, the pangenome-based tool *HaploCart* (Rubin et al., 2023), which classifies human mitochondrial haplogroups, penalises reference paths where no reads map with an empirically determined probability. Originally, the degree of penalisation was determined empirically by testing the performance of the *soibean* model for differentiating various sources at species level (Vogel et al., 2024). Assuming that the level of genetic diversity within human mitochondrial haplogroups is more akin to our intraspecific reference data, we tested adapting the penalties for unsupported paths to match the *HaploCart* model of Rubin et al. (2023). However, running initial tests showed no difference in the log-likelihoods and placements between the different penalties (results not shown), indicating that the modification of *soibean*’s likelihood model is unlikely to overcome the challenges caused by low genetic variation within the reference panel.

### Implications for *soibean*’s application to ancient environmental DNA

The benchmarking of *soibean*’s adapted workflow using simulated DNA of varying quality and intraspecific reference panels of four species revealed differences with important implications for applying the analysis approach to empirical data. Since we did not observe a strong effect of DNA damage or fragment length distribution on placement specificity, we conclude that sequence reads with high DNA deamination frequency and varying fragment length distribution (representative of metagenomic shotgun sequencing before or after applying hybridization capture), are suitable for phylogenetic inferences using *soibean*’s adapted workflow.

In contrast, we observed strong effects of fragment number on overall placement specificity, and on the ability to identify haplogroups. Based on the specific simulation results for each species, we infer a minimum of 50–100 DNA fragments are required for reliable haplogroup identification for beluga whales, bowhead whales, and narwhals. For harp seals, we were unable to infer a reliable fragment threshold for haplogroup identification. In general, placements of empirical data should be treated with caution.

### Phylogeographic inference from the empirical data

All three beluga whale empirical samples are of historical age (17th and 18th century) and were retrieved from a marine sediment core collected in Oqatsuut in Qeqertarsuup Tunua (Disco Bay), West Greenland. Contemporary belugas in this area are part of the Eastern-High Arctic-Baffin Bay management stock, which migrates annually along the West Greenland coast from summering grounds in the north to wintering grounds further south (Hobbs et al., 2019). Contemporary beluga whales have a circumpolar distribution and high mitochondrial genetic diversity (π = 0.0027) and are split into four genetically distinct and geographically well-defined haplogroups (A–D) (Skovrind et al., 2021). Of these, haplogroup C is most prevalent globally – albeit absent in the Sea of Okhotsk – and is present in 44% (109/248 individuals) of our reference genomes. In reference samples from the Eastern-High Arctic-Baffin Bay management stock, it is present at 58% frequency (19 of 33 individuals).

The environmental samples are all placed in haplogroup C, albeit with varying levels of specificity. The beluga sample with the lowest read number (n = 45) was placed ancestral to a cluster of four closely-related haplotypes that differ by a maximum of six nucleotide positions. These include individuals from the James Bay and Eastern Hudson Bay management stocks in Canada, but also from Grise Fiord (in Ellesmere Island, Canada) and Qeqertarsuaq (in Qeqertarsuup Tunua, West Greenland). The latter two localities are both part of the Eastern-High Arctic-Baffin Bay stock (Hobbs et al., 2019). The beluga sample with the highest read number (n = 136) was placed on a single branch ancestral to the majority of haplogroup C reference genomes, to the exclusion of a divergent haplogroup-C lineage found only in four individuals (DL7651, DL0231, DL0233, CookInletSAMN12238539) in Alaska and West Greenland.

The beluga sample with 53 reads was placed on a single tip branch, representing an individual sampled in Grise Fiord, and represents the highest level of specificity of all of our beluga samples. The placement of our environmental sample, which was collected in Qeqertarsuaq 1300 km southeast of Grise Fiord, supports genetic connectivity across the wide-ranging Eastern-High Arctic-Baffin Bay stock (Hobbs et al., 2019).

The consistent placement of all three environmental beluga whale samples in haplogroup C may be explained by the species’ relatively high genetic diversity and the high level of divergence among haplogroups in the reference data. However, closely related haplotypes within haplogroup C are shared across several beluga whale management stocks, limiting more specific phylogeographic interpretations. Differences in placement specificity may partly reflect the number of recovered reads, although read number alone does not explain the observed differences.

All four empirical bowhead whale samples derive geographically from the East Canada-West Greenland stock and range in age from 9.3 ± 0.8 cal ka BP to 1710–1730 CE. All were placed on a single branch in haplogroup E, representing a 4,000-year old ancient bowhead whale sequence from Svalbard. The specificity of the placements across samples may indicate that this reference sequence is the closest available representative of an otherwise undersampled mitochondrial lineage. Bowhead whales show limited phylogeographic structuring, with five main haplogroups (A–E) found at different frequencies across the four management stocks recognised by the International Whaling Commission (Westbury, Brown, et al., 2026; Westbury, Freymueller, et al., 2026). Haplogroup E includes only individuals from the two Atlantic Arctic stocks – East Canada-West Greenland and East Greenland-Svalbard-Barents Sea – and is also the only haplogroup not found in contemporary bowhead whales in the Sea of Okhotsk). Long-term, continuous gene flow between the East Canada-West Greenland and East Greenland-Svalbard-Barents Sea stocks across the Holocene ceased during commercial whaling (Westbury, Brown, et al., 2026). Our findings support the close genetic affinity of bowhead whales west and east of Greenland during the Holocene.

Our seven environmental narwhal samples were from marine sediment cores in Northwest and North Greenland. Our analysis revealed that placements included branches from multiple haplogroups for all but two samples, which both grouped within haplogroup A. Haplogroup A is present across the narwhal range and found at highest frequency in Melville Bay, where one of the two environmental samples (10.4 ± 1.0 cal ka BP) is from. The other environmental sample in Haplogroup A is from Hall Basin in the northern part of Nares Strait, which separates Ellesmere Island from Greenland. The sample, aged 3.7 ± 0.0 cal ka BP, was placed on a branch ancestral to three contemporary narwhals from Eastern Baffin Island and East Greenland. After millennia of early Holocene warming, the Nares Strait opened ∼9 ka BP (Jennings et al., 2011), facilitating the passage of narwhals between areas west and east of Greenland (Schreiber et al., 2025). The phylogenetic placement of our environmental sample in agreement with inferences of population connectivity via the Nares Strait during the mid-Holocene.

The remaining five environmental narwhal samples were from Hall Basin and Lincoln Sea north of Greenland and range in age from 7.5–2.5 cal ka BP. All placements included branches ancestral to or part of multiple haplogroups, reflecting the overall lower placement specificity of our tests of simulated narwhal DNA. This may in large part be driven by the low genetic diversity of narwhals (π = 0.0011) and low differentiation among the four haplogroups; mean genetic distances (0.0009–0.002) are 2.6–4.9 times lower than among beluga whale haplogroups (0.0023–0.0097). As for beluga whale and bowhead whale, the narwhal simulations revealed that placement specificity and proportion of correctly predicted haplogroups increased with fragment number. Longer fragments also increased the proportion of correctly predicted haplogroups with only 50 simulated fragments, while DNA damage had no clear effect on placement specificity. Although the empirical narwhal samples were processed using hybridization capture, their mean fragment lengths were closer to the 45 bp simulated for shotgun sequencing than to the 85 bp simulated for capture data. The low fragment number in the empirical narwhal samples (n = 41–111), together with the low genetic diversity and differentiation represented in the reference data, may explain their low placement specificity.

The empirical harp seal samples ranged in age from 11–0.3 cal ka BP, with per-sample read numbers of 44 to 1,814. For this species, we observed that reads were often placed on a single ancestral branch in the respective phylogeographic trees. This may reflect the effect of the diversity of the ancient samples not being represented in the tips of the phylogeographic trees, thus resembling lowest-common-ancestor placements. The two samples from Melville Bay (11 ± 1.2 cal ka BP) and Qajaa (3–4 ka cal BP), both in West Greenland, were placed on the same branch, ancestral to haplogroups D–F. Contemporary individuals belonging to haplogroups D–F are found in all four harp seal populations, including the Newfoundland population (Carr et al., 2015), which is known to migrate along the west coast of Greenland during summer (Pierce, 1992; Rosing-Asvid, 2008). In contrast, we observed the most phylogeographically informative placements for two samples: the placement of the Northeast Greenland sample (n = 44 reads), aged 7.9 ± 0.2 cal ka BP, in Haplogroup F included two tip branches, which correspond to individuals KP942531 and KP942535 of the White Sea population (Carr et al., 2015). The younger Nipisat sample (n = 273 reads), aged 0.5 ± 0.2 cal ka BP, was placed on a branch in haplogroup A that comprised seven individuals; six are part of the Newfoundland and Labrador ice front population (KP942548, KP942550, KP942564, KP942566, KP942567, KP942570), and one (KP942560) is part of the Southern Gulf population (Carr et al., 2015; Fig S4A). Haplogroup A is the most abundant haplogroup (66%) in contemporary harp seals and is well differentiated from the remaining six haplogroups with mean genetic distances of 0.0029– 0.0061. The absence of haplogroup A in the placements of all the older environmental harp seal samples may indicate a temporal shift in the phylogeographic structure of the species, which has experienced substantial hunting pressure in the past 200 years (Stenson & Hammill, 2012; Vibe, 1967). The relatively low number of harp seal reference genomes may also have contributed to the low placement specificity of our empirical data. The reference dataset contained only 53 mitogenomes, all lacking the highly variable control region. This may have limited the representation of population-level variation and affected the reconstruction of ancestral nodes, potentially explaining why placement specificity did not improve with fragment number. The empirical harp seal placements should therefore be interpreted with caution, as the simulations showed low placement accuracy at both the haplogroup and individual reference-genome level.

### Factors affecting placement specificity and guidance for future studies

Using simulated and empirical marine mammal ancient environmental DNA, we observed differences in the performance of *soibean*’s adapted workflow among our four target species. For species with a relatively high number of available reference genomes, relatively comprehensive spatial sampling, high intraspecific diversity, and clearly differentiated haplogroups – such as beluga whales and bowhead whales – we demonstrated reliable haplogroup-level placements even with low fragment numbers, low fragment length, and high DNA deamination frequency. However, a large reference dataset is not automatically informative if the reference genomes are characterized by low intraspecific diversity and low differentiation of haplogroups, as observed for narwhals, where placements were distributed across multiple branches and haplogroups. Similarly, a relatively low number of incomplete reference genomes can reduce specificity even if intraspecific diversity is high, as observed for harp seals.

When considering the different characteristics typically used to describe ancient environmental DNA samples, we found that fragment number was the most important input-related factor, while fragment length and DNA damage had a smaller and/or conditional effect. We recommend benchmarking when working with a new set of species to identify species-specific strengths and weaknesses (e.g. lower specificity as observed here for harp seal), which can then guide the interpretation of applying the workflow on empirical data.

## Materials & methods

### Compilation of intraspecific reference genome datasets

We generated intraspecific pangenome graphs for four marine mammal species for which range-wide mitochondrial reference genomes have been published, and for which we had access to empirical ancient environmental DNA data. Beluga whales, bowhead whales, and narwhals are found in the Arctic year-round, while harp seals seasonally occur along the East and West coast of Greenland (Burns et al., 1993; Hobbs et al., 2019; Pierce, 1992). For each species, we only included reference genomes with known provenance. For each of the four species, we calculated mitochondrial nucleotide diversities (π) in R using the *pegas* package (Paradis et al., 2009). We retrieved information on already identified haplogroups and phylogeographic structure from the literature (beluga whales, harp seals), or defined the haplogroups based on a phylogeographic analysis of the available reference data (bowhead whales, narwhals), which for most species was sourced from multiple publications.

We compiled the beluga whale pangenome graph from 248 available mitochondrial genomes, which represent most of the recognised management stocks (Hobbs et al., 2019). The dataset comprised 207 contemporary genomes (Kim et al., 2017; Louis et al., 2021; Skovrind et al., 2017, 2021) and 41 historical genomes from the Mackenzie Delta in North-West Canada that span the past 700 years in age (Skovrind et al., 2024). Beluga whales have a relatively high mitochondrial nucleotide diversity (π = 0.0027), and their mitochondrial phylogeny comprises four distinct haplogroups (A–D, defined by Skovrind et al., 2021), which display some phylogeographic structure (Skovrind et al., 2021): haplogroup A is only found in the Atlantic Arctic; haplogroup B is only found in the Pacific Arctic; haplogroups C and D are omnipresent. The four haplogroups differ in frequencies among management units (termed stocks) and are differentiated from each other by at least 31 nucleotide positions (Fig. S5).

We compiled the bowhead whale pangenome graph based on 181 published mitochondrial genomes, which represent both contemporary, Holocene, and Late Pleistocene individuals (Bachmann et al., 2021; Keane et al., 2015; Nyhus et al., 2016; Sasaki et al., 2005; Westbury, Brown, et al., 2026; Westbury, Freymueller, et al., 2026). The reference genomes represent all four stocks recognised by the International Whaling Commission (Baird & Bickham, 2021). Previous studies have described a relatively high genetic diversity of bowhead whales (π = 0.0024, calculated here for the compiled 181 genomes), with evidence for some spatial and temporal structuring when specific regions of the mitochondrial genome were analyzed (Alter et al., 2012; Bachmann et al., 2021). There is limited phylogeographic structuring when whole mitochondrial genomes were analyzed, with some differences in the presence and frequency of distinct haplogroups in the four stocks (Nyhus et al., 2016; Westbury, Brown, et al., 2026). Here, we define five (A–F) haplogroups, which we for ease of reference indicate in the published haplotype networks from Westbury, Brown, et al. (2026) and Westbury, Freymueller, et al. (2026) in Supplementary Figures S2A and 2B.

We compiled the narwhal pangenome graph based on 122 contemporary mitochondrial genomes sampled across the species range (Arnason et al., 2004; Louis et al., 2020). Narwhals have very low levels of mitochondrial nucleotide diversities (π = 0.0011) and limited phylogeographic structuring (except for Svalbard individuals). Here, we define four distinct haplogroups (A–D), which we for ease of reference indicate in the published phylogeny of 121 of the reference genomes from (Louis et al., 2020) in Supplementary Figure S3.

The harp seal pangenome graph was compiled based on 53 partial mitochondrial genomes sampled at four geographic regions where harp seals are known to congregate and reproduce (Carr et al., 2015). The control region region is not included in the reference genomes, which is otherwise present in the other species datasets. Despite this, harp seals are relatively diverse (π = 0.0033; Fig. S8), and Carr et al. (2015) defined six major haplogroups (A–F) that show some degree of frequency-based phylogeographic structuring.

### Adaptation of *soibean*’s reference pangenome graphs

The mitochondrial genomes, which we term reference genomes in the context of this study, of each of the four species were processed using the following steps: first, we identified the longest common substring in all reference genomes and set this substring to be the start to account for the circular genome. We then performed a multiple sequence alignment on each species’ set of reference genomes using *MAFFT* (v. 7.526; (Katoh & Standley, 2013), constructed phylogenetic trees with *RAxML* (v8.2.13; Stamatakis, 2014) using a HKY substitution model (Hasegawa et al., 1985), and resolved the ancestral states of the tree nodes using *IQ-TREE* (Nguyen et al., 2015). We used the processed reference genomes (including the ancestral nodes) as input for constructing species-specific pangenome graphs using *vg* (Garrison et al., 2018; Paten et al., 2018). The described steps for creating custom, species-specific pangenome graphs have been compiled in a script (named *soibeanHarvest*), which can be found on the *vgan* GitHub repository in the tool section (https://github.com/grenaud/vgan). We also deposited a yaml configuration file for setting up a *conda* environment, which contains all software dependencies needed for running the script, and two external python scripts, one for rotating the longest common substring, and one for extracting the ancestral state sequences on GitHub (https://github.com/nicolaavogel/soibeanHarvest).

We observed some differences in the topology of the phylogenetic trees constructed with *RAxML* and the published phylogenies for beluga whales, narwhals, and harp seals, which were generated using Bayesian statistical approaches (Carr et al., 2015; Louis et al., 2020; Skovrind et al., 2021). However, we found the clustering of haplogroups was consistent between our trees and the published trees, and differences were restricted to the placement of and distances among haplogroups. In addition to using a different statistical approach, we further did not include outgroups in our multiple sequence alignment to root the phylogenetic trees. In *soibean*, the ancestral state N1 of the maximum likelihood tree is automatically set as the root of all tree graph combinations. Consequently, if the MCMC sampling is unable to find a position in the tree, it can pool at N1, thus reflecting the uncertainty of the placement. Rooting the tree with an outgroup may bias the MCMC sampling towards that outgroup, potentially leading to incorrect placements. For beluga whales, narwhals, and harp seals, reference genomes shared between the published phylogenies and our maximum-likelihood trees were identified based on their tip labels. We used these shared references to transfer the published haplogroup definitions to the corresponding clades in our trees. For bowhead whales, tip labels were similarly used to identify reference genomes included in previous studies. However, as no published phylogeny included both the ancient and range-wide reference genomes used here, the bowhead whale haplogroups were defined based on the topology of our maximum-likelihood tree.

*soibean* has been developed to distinguish species or subspecies within a family or genus. This paper marks the first time *soibean* is used for intraspecific phylogenetic placement of environmental DNA. To compare the level of nucleotide diversity among species previously distinguished using *soibean* with the intraspecific diversity of the species analysed here, we estimated nucleotide diversity (π) within the subfamily Phocinae, to which all four seal species in the four-source example of Vogel et al. (2024) belong. We downloaded all complete mitochondrial genomes available for members of the Phocinae subfamily from the NCBI databases (n = 90; search completed 14th Dec. 2024), aligned the sequences using *MAFFT* (Katoh & Standley, 2013), and calculated π in R using the *pegas* package (Paradis et al., 2009).

### Benchmarking

To test the specificity and sensitivity of our approach, we performed phylogenetic placements on simulated DNA for the four marine mammal species, for which we constructed intraspecific pangenome graphs. For all simulations, we used *gargammel* (Renaud et al., 2017) and *ART* (Huang et al., 2012) to extract DNA fragments of specified lengths from a reference genome, added DNA deaminations, and concatenated sequencing adapters. Finally, we used *leeHom* (Renaud et al., 2014) for merging paired-end reads and removing adapters from the simulated fragments. We repeated each simulation ten times, compiling the respective placements to verify that the observed pattern of placements represent the specificity of our analytic approach, and not the randomness introduced by simulating a low number of DNA fragments.

Using one reference genome per species, we investigated the effect of three parameters typically used to describe DNA preservation: DNA deamination frequency (DNA damage), fragment length distribution, and number of DNA fragments. We defined three DNA damage profiles: (i) ‘none’, meaning the absence of DNA deamination; (ii) ‘low’, which is based on parameters extracted from our empirical environmental sample with the highest number of unique reads assigned to one species (n = 1,814 reads assigned to harp seal, estimated sample age: 11 ± 1.2 cal ka BP; mean deamination frequency 5–14% across the last 3 bp); (iii) ‘high’, which is equivalent to the relatively high deamination frequencies (15-30%) used by Vogel et al. (2024) in the benchmarks of the original *soibean* publication, which are derived from Günther et al. (2015).

In addition to different DNA damage scenarios, we investigated the effect of simulating DNA fragments with different fragment length distribution and varying numbers of fragments. We generated 50, 100, 500 and 1000 fragments from one distribution with a median fragment length of 45bp, typical for shotgun sequencing of ancient DNA (Vogel et al., 2024), and one distribution with a median fragment length of 85 bp, typical for hybridization capture of ancient DNA (Nota et al., 2024).

To evaluate the specificity of our phylogenetic placements, we calculated the branch distance of *soibean’s* prediction to the simulation source and the average distance across ten bootstraps for each species and DNA preservation scenario. Specifically, we calculated the branch distance of each accepted result of the MCMC sampling. An accepted result of an MCMC sampling step represents an equal or improved log-likelihood estimated by *soibean*’s likelihood function, after the MCMC burn-in phase of 75,000 iterations.

Finally, we tested the effects of samples containing DNA from two different source genomes using simulated beluga whale DNA (Table S4). Beluga whales were specifically chosen for this due to the availability of spatially comprehensive reference genomes, and the fact that its mitochondrial phylogenetic structure has been described extensively (Skovrind et al., 2017, 2021, 2024). The goal was several-fold: (i) to test if we could identify the contributing sources in our simulated data; (ii) to assess if we could observe a significantly increased likelihood for two sources compared to one; (iii) to infer the minimum number of DNA fragments needed to identify two sources in our empirical data. We selected two beluga whale mitochondrial genomes from two of the four defined haplogroups (A and B; ∼ 0.0095 phylogenetic branch distance), and simulated 50, 100, 500, and 1000 fragments for each source genome using the ‘low’ DNA damage parameters described previously, thus reflecting the characteristics of our empirical data. The simulated fragments of each fragment count were then combined into one file and processed as the single source simulations. We chose this setting of simulation parameters as it reflects the characteristics of our empirical data and allows us to examine the possibility for inferring more than one source.

All simulated fastq files, relevant metadata, and the constructed *RAxML* trees for the four species can be found at https://github.com/nicolaavogel/soibeanHarvest.

### Marine mammal ancient environmental DNA

We analysed marine mammal mitochondrial DNA recovered from ancient environmental samples using hybridization capture (Fig. 1, Table S1), whereas the simulations additionally included data with the shorter fragment-length distribution typical of shotgun sequencing. The data from four marine sediment cores with estimated ages of 12–2.5 calibrated thousands of years before present (cal ka BP) is from Schreiber et al. (2025). We present novel data retrieved from one additional marine sediment core dated 0.3–0.2 cal ka BP (Mikkelsen et al., 2018), and three terrestrial archaeofaunal deposits dated 4–3 cal ka BP (Seersholm et al., 2016) and 0.5–0.3 cal ka BP (from two localities; Grønnow, 2022). Details on the laboratory workflow that was used to process existing and novel environmental samples, including subsampling, DNA extraction, library build, hybridization capture, and sequencing, followed the protocols described in Schreiber et al. (2025). For several sediment core samples, we repeated the laboratory processing to increasee the number of unique reads per sample and species (Table S1).

Raw sequencing files were processed with *leeHom* (Renaud et al., 2014) to merge paired-end reads and remove adapters. Merged reads were filtered with *sga* (Simpson & Durbin, 2012) to remove duplicates, homopolymers, and to exclude reads shorter than 30 bp. Filtered reads were aligned to a reference database containing complete vertebrate mitochondrial genomes and the complete refseq database of mitochondrial genomes (downloaded from the NCBI databases on 17th Oct. 2023) using *bowtie2* (Langmead & Salzberg, 2012). The alignment files were then parsed to *ngsLCA* (Wang et al., 2022) to filter alignments using a lowest-common-ancestor approach with a read similarity threshold of 98%. Finally, we subset the filtered read files with *seqtk* (https://github.com/lh3/seqtk) using the names of DNA reads assigned to a specific species.

We retrieved sufficient data for analysis – at least 41 unique reads assigned to a target species – from 26 samples (Table S1). Overall, the samples had a median of 90 unique reads assigned to a single species, with a minimum of 41 and a maximum of 1,814 unique reads. Our compilation comprised six species (beluga whale, bowhead whale, narwhal; and three pinniped species: bearded seal (*Erignathus barbatus*), harp seal, and ringed seal (*Pusa hispida*). We did not further analyze the bearded seal and ringed seal samples, as there were too few publicly available mitochondrial genomes (n = 1 and n = 3, respectively) at the time this study was initiated to construct pangenome graphs.

We analysed 19 environmental samples with >40 reads, including three beluga whale, four bowhead whale, seven narwhal, and five harp seal samples. The samples were obtained from marine sediment cores and archaeofaunal middens across Greenland and ranged in age from the Early Holocene to the 18th century CE. Further details on sample locality, age, and read characteristics are provided in Figure 1 and Table S1.

## Acknowledgements

The study was supported by funding from the Independent Research Fund Denmark, Sapere Aude: DFF-Forskningsleder, grant no 9064-00025B to EDL and grant no 9064-00036B to SR, Independent Research Fund Denmark EliteForsk to EDL, and Villum Fonden Young Investigator Programme grant no. 37352 to EDL. Additional support was given from the Danish National Research Foundation – Center for Ancient Environmental Genomics (CAEG) (DNRF174) to MWP and NAV. NAV and GR also want to acknowledge the support of Novo Nordisk Data Science Investigator grant number NNF20OC0062491, which funded NAV’s PhD scholarship. We would like to thank Frederik Valeur Seersholm and Anne Marie Høier Eriksen for contributing archaeofaunal midden samples to the analysis.

## Author contributions

Conceptualization: LS, NAV, SR, EDL; Formal analysis: LS, NAV; Funding acquisition: MWP, GR, SR, EDL; Methodology: NAV; Resources: MWP, GR, SR, EDL; Supervision: MWP, SR, EDL; Visualization: LS, NAV; Writing – original draft: LS, NAV, EDL; Writing – review and editing: MWP, GR, SR.

## Data availability

Previously published raw sequencing data are available at the Sequence Read Archive (SRA) under BioProject PRJNA1211513, and newly generated data are available on European Nucleotide Archive (ENA) under BioProject PRJEB132652. Supplementary table S1 lists individual accession numbers of the respective sequencing libraries.

