## Supplementary figures for "Intraspecific phylogeographic inference of ancient environmental DNA from marine mammals"

**Supplementary material for “Intraspecific phylogeographic inference of ancient environmental DNA from marine mammals”**

Lennart Schreiber^1,2,3,*^, Nicola Alexandra Vogel^1,4*^, Gabriel Renaud^4,5^, Mikkel Winther Pedersen^1^, Sofia Ribeiro^1,2^, Eline D. Lorenzen^1^

*1 Globe Institute, University of Copenhagen, Denmark*

*2 Department of Glaciology and Climate, Geological Survey of Denmark and Greenland, Øster Voldgade 10, 1350 Copenhagen K, Denmark*

*3 Department of Biology, KU Leuven, Leuven, Belgium*

*4 Department of Health Technology, Section for Bioinformatics, Technical University of Denmark, Kongens Lyngby, Denmark*

*5 Department of Computer Science and Software Engineering, Université Laval, Québec, Canada*

* Authors contributed equally to the work

Corresponding authors: Lennart Schreiber lennart.schreiber@kuleuven.be, Nicola Vogel nicola.vogel@sund.ku.dk, Eline Lorenzen elinelorenzen@sund.ku.dk

**Content:**

1. Legends for Supplementary Tables S1–S4
2. Supplementary figures S1–S6

1. Legends for Supplementary Tables S1–S4

**Supplementary Table S1** Overview of ancient environmental marine mammal DNA. The table includes sample ID, species, provenance, and number of DNA sequence reads mapping uniquely to the target species. We did not further analyze the bearded seal and ringed seal samples (yellow), as there were too few publicly available mitochondrial genomes (n = 1 and n = 3, respectively) at the time this study was initiated to construct pangenome graphs. Geographic locations of the sites are shown in Fig. 1.

**Supplementary Table S2** Accuracy of the haplogroup predictions using single-source simulated DNA. For each simulation, the results of the ten bootstraps were compiled and the predicted haplogroups were compared to the source haplogroup. The proportion (%) represents the fraction of accepted placements assigned to each unique predicted haplogroup relative to the total number of accepted placements; cases in which the predicted haplogroup matches the source haplogroup are highlighted in bold.

**Supplementary Table S3** Accuracy of the haplogroup predictions using two-source simulated DNA. For each simulation, the k-parameter of soibean was set to 1 or 2 respectively, and the results of the ten bootstraps was compiled and the predicted haplogroups were compared to the source haplogroup. The proportion (%) represents the fraction of accepted placements assigned to each unique predicted haplogroup relative to the total number of accepted placements; cases in which the predicted haplogroups matches the source haplogroups are highlighted in bold.

**Supplementary Table S4** Overview of the ancient DNA simulations used for benchmarking.

2. Supplementary figures S1–S6

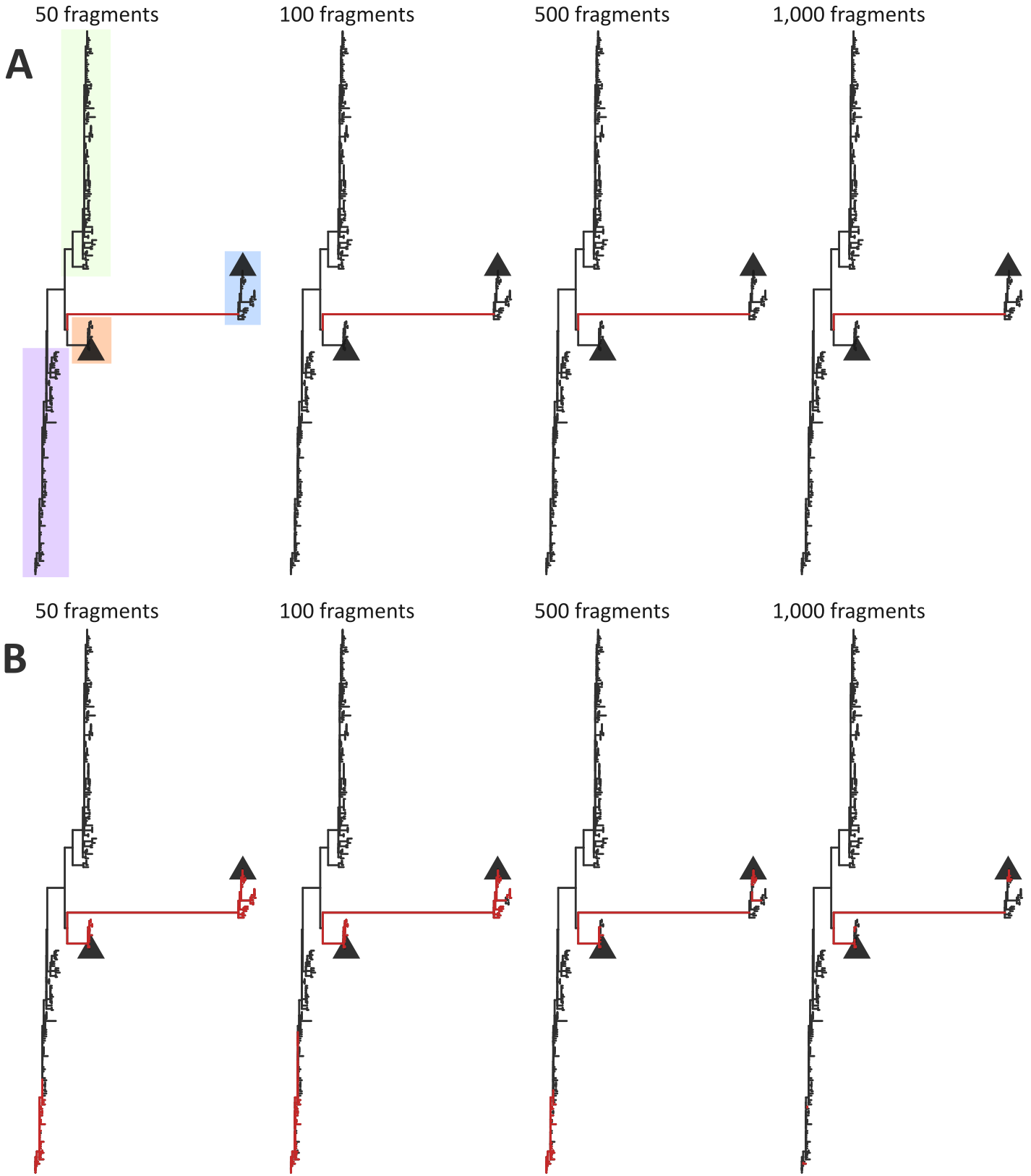

**Fig. S1 Maximum-likelihood trees for the two-source simulated data of beluga whale DNA. A** *soibean’s* single-source (k = 1) prediction of simulated beluga fragments from two individuals of different haplogroups (A and B). We tested four different per-source fragment numbers (50, 100, 500, 1,000). The two-source genomes are indicated with a black triangle, and predicted placements are marked in red. Reference genomes belonging to haplogroup A are indicated in blue and B in orange. The two additional main haplogroups in beluga whales are C in green and D in purple. **B** *soibean’s* two-source (k = 2) prediction of simulated beluga ancient DNA fragments from two individuals of different haplogroups (A and B).

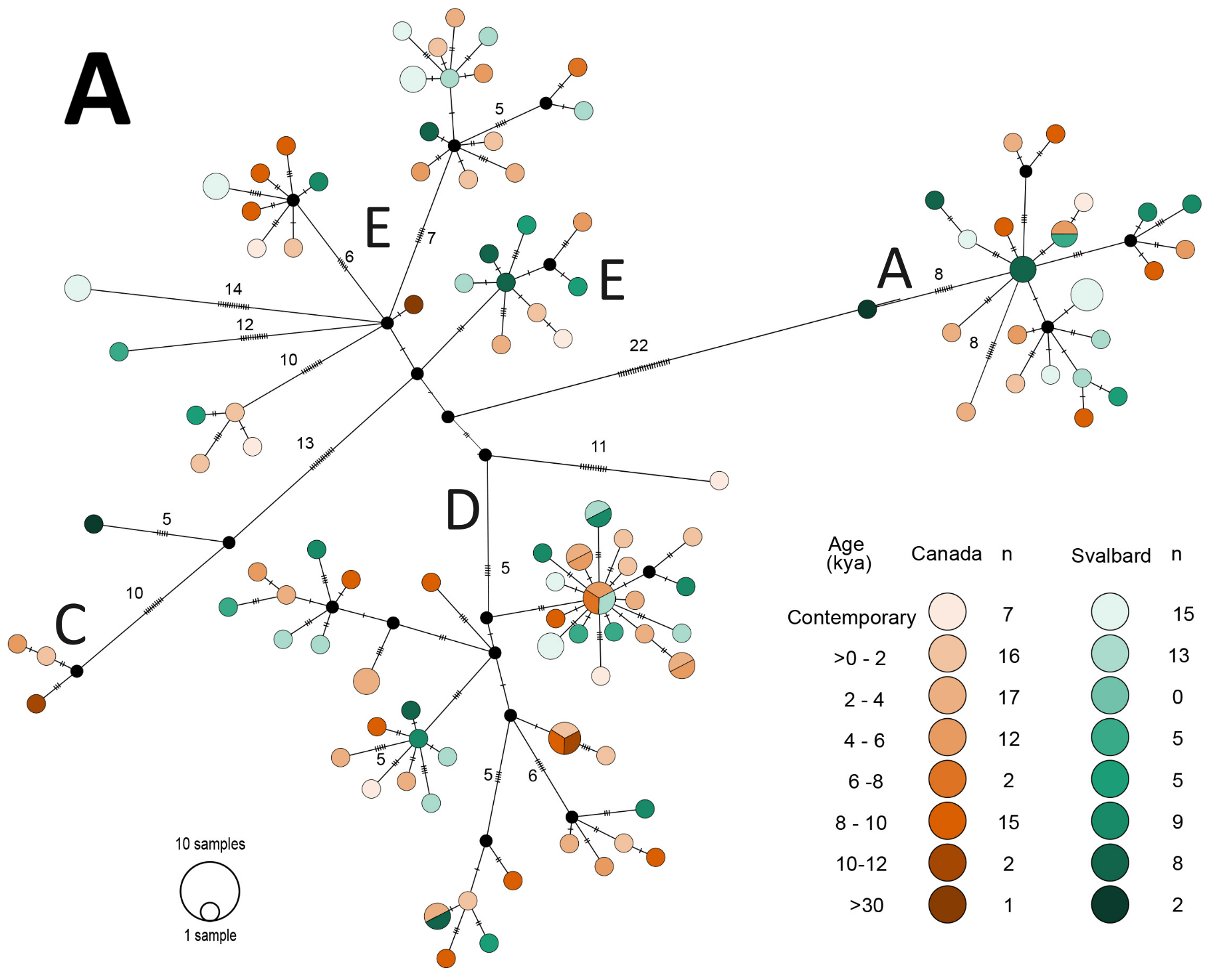

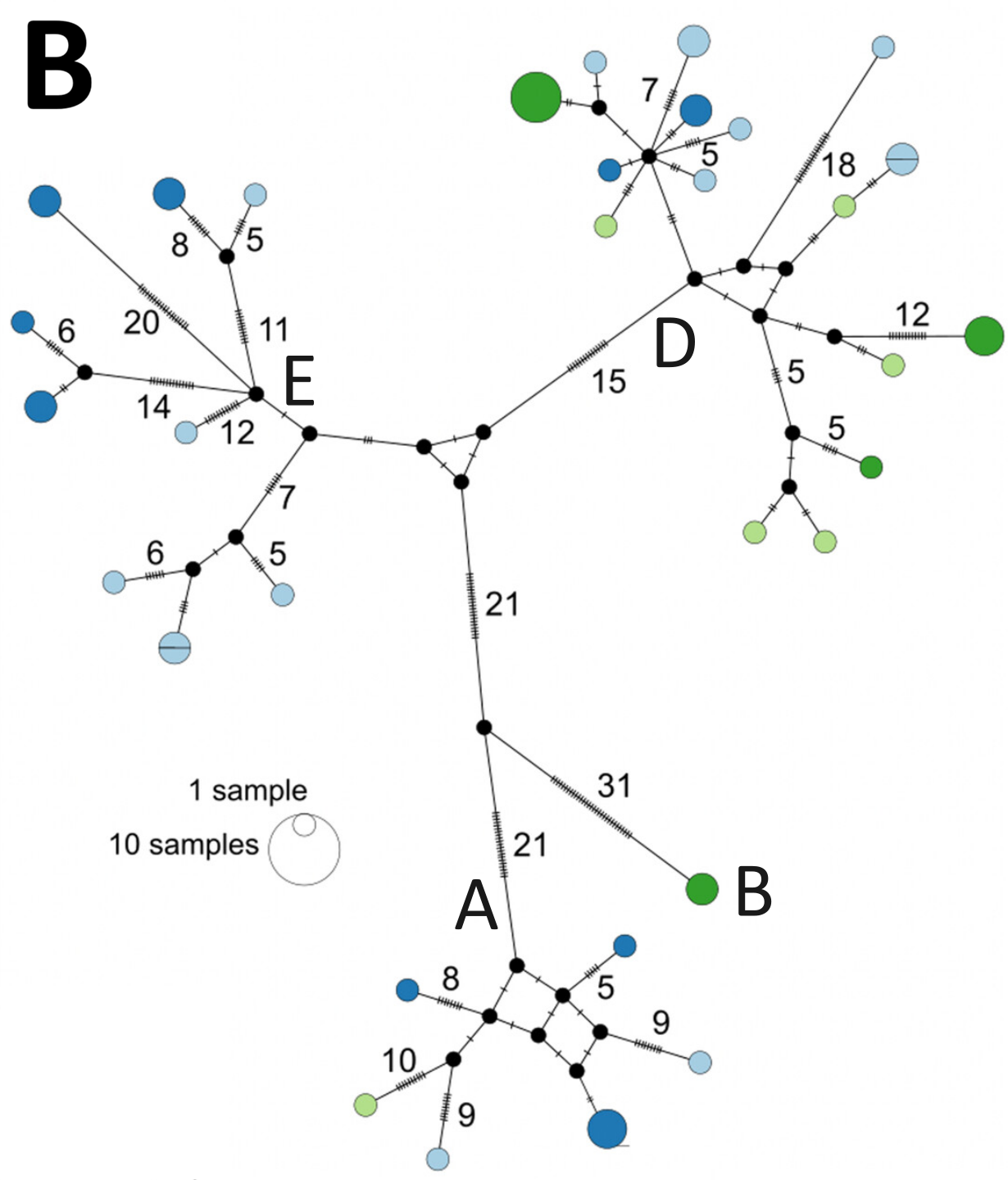

**Fig. S2 Published bowhead whale mitochondrial haplotype networks annotated with the haplogroup IDs used in this study.** We defined five haplogroups (A-E) among the available bowhead whale reference genomes. For ease of reference with the original publications, we indicate here the haplogroup IDs discussed in the main text. **A** Haplotype network from Westbury et al. (2026) showing 87 haplotypes identified among 129 reference genomes. The samples include Late Pleistocene (>30 cal ka BP), Holocene (12–0.5 cal ka BP) and contemporary sequences from the Atlantic Arctic, with samples from the Canadian Arctic Archipelago in orange and the Svalbard Archipelago in green. The positions of Haplogroups A, C, D, and E are indicated. **B** Median-joining network from Westbury, Freymueller et al. (2026) showing 32 haplotypes identified among 48 contemporary reference genomes sampled across the four recognised bowhead whale stocks, which are coloured in shades of blue (Atlantic Arctic) and green (Pacific Arctic). The positions of Haplogroups A, B, C, D and E are indicated.

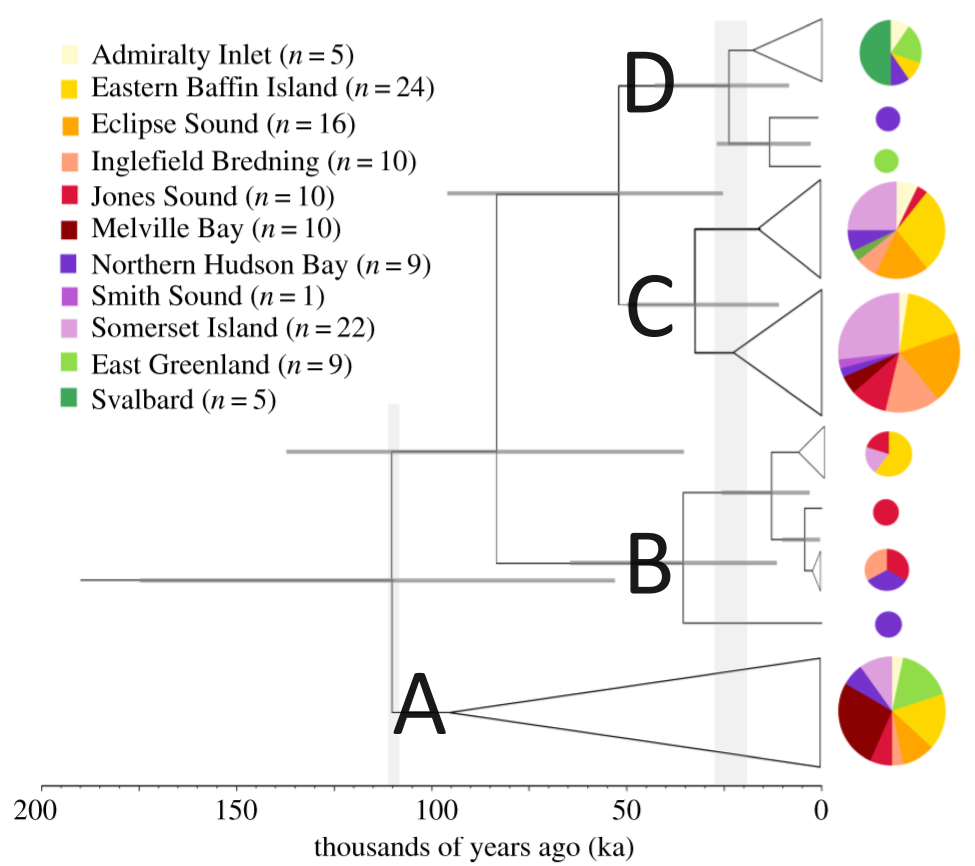

**Fig. S3 Narwhal mitochondrial phylogeny annotated with the haplogroup IDs used in this study.** The time-calibrated phylogeny from Louis et al. (2020) contains 64 haplotypes identified among 121 mitochondrial genome sequences. Horizontal grey bars represent the 95% highest posterior density intervals of divergence-time estimates, and nodes with posterior probabilities below 0.9 are collapsed. Pie-chart colours and sizes indicate stock membership and the relative number of individuals, respectively. The positions of Haplogroups A, B, C, and D are indicated.

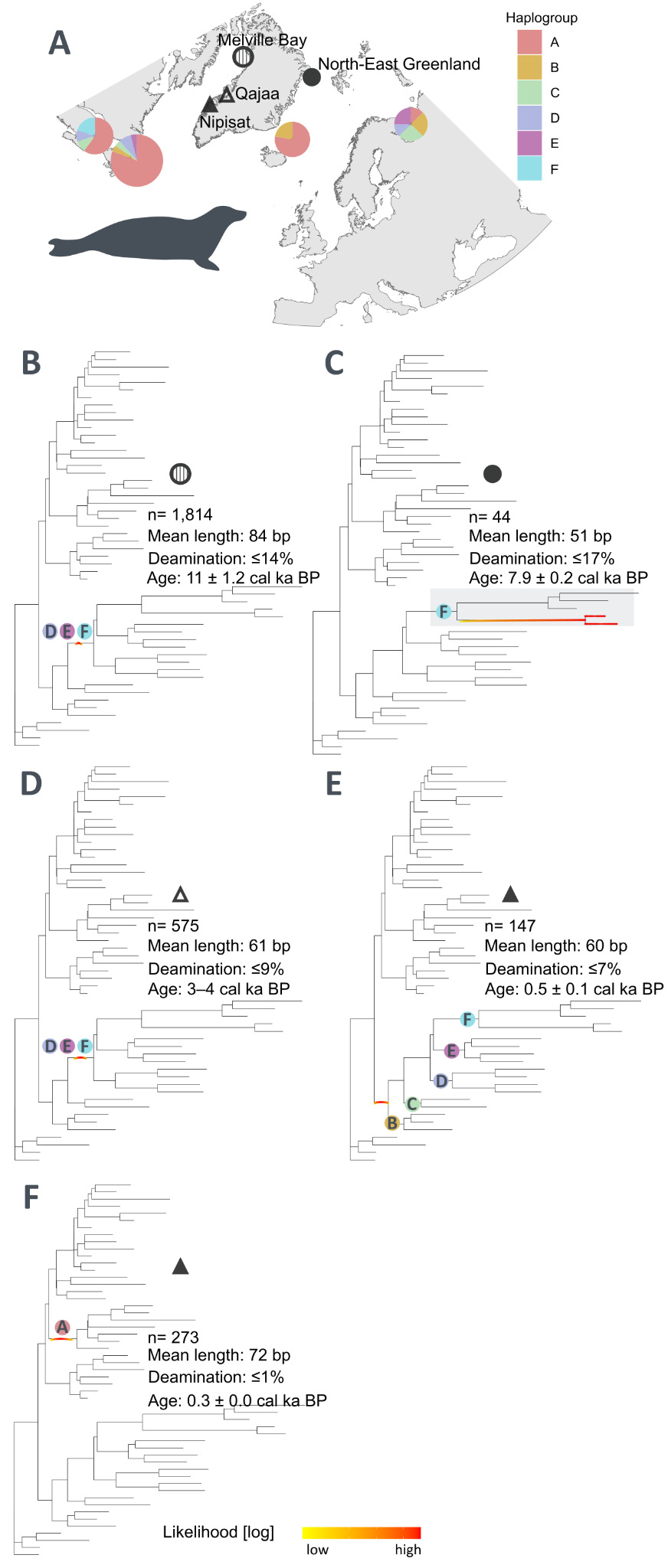

**Fig. S4 Phylogeography of the partial reference genomes of contemporary harp seals and placement of environmental harp seal DNA. A** Map showing the geographic distribution of the six major haplogroups (A-F) found among 53 contemporary harp seals from Carr et al. 2015. The size of each pie chart indicates the relative sample size at each locality. Harp seals have a mitochondrial nucleotide diversity (π) of 0.0033, while the genetic distance between haplogroups ranges from 0.0052 to 0.0061. The locality of the harp seal environmental samples is indicated on the map. **B-F** Phylogenetic placement of environmental harp seal DNA retrieved from sediment cores from Melville Bay and North-East Greenland shelf, and from archaeological middens from Qajaa and Nipisat. Harp seal silhouette credit: Anna Bang Kvorning.

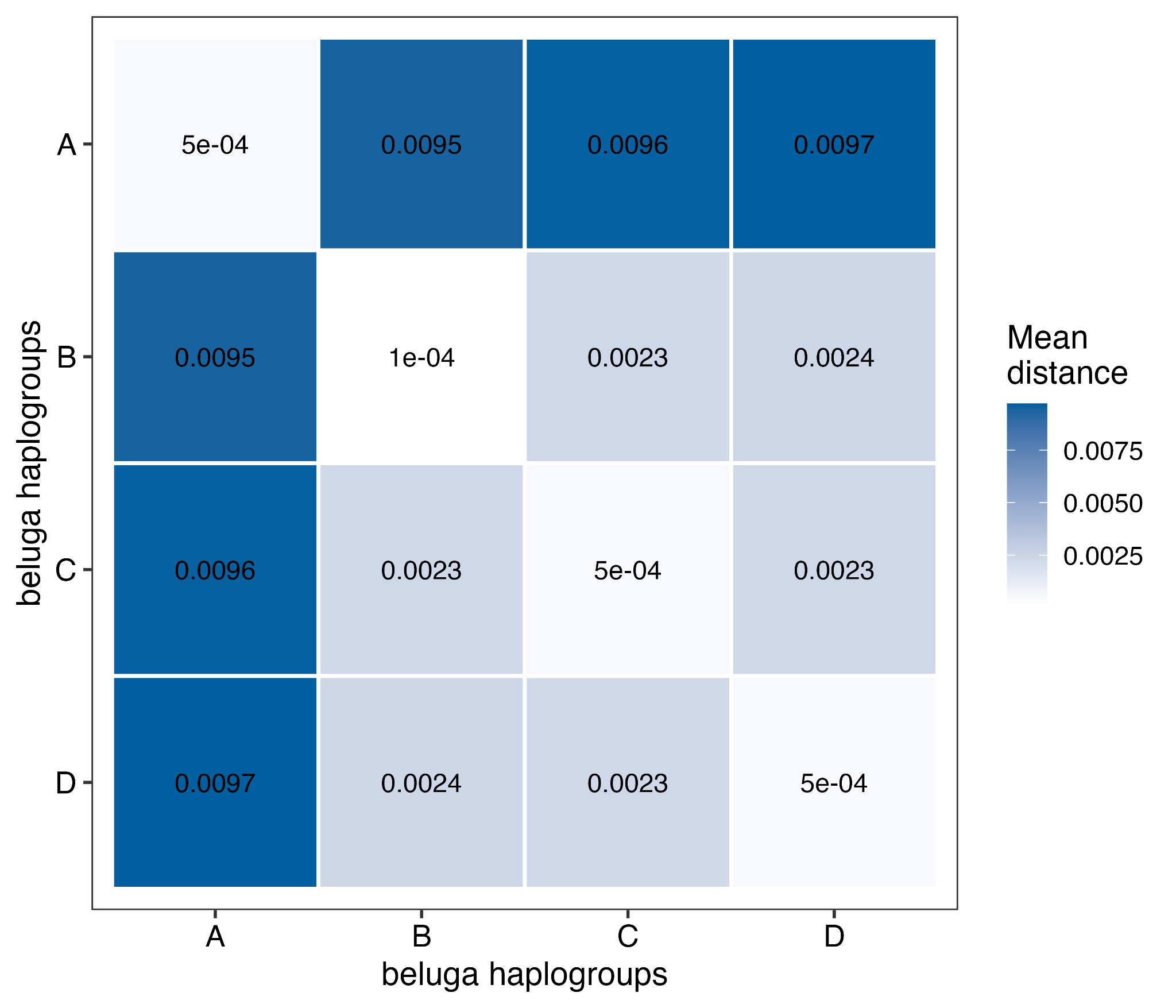

**Fig. S5 Mean genetic distance between beluga whale mitochondrial haplogroups.** Values were calculated using the phylogenetic distances estimated with a *RAxML* maximum likelihood tree and therefore represent the phylogenetic diversity within and between haplogroups of the same species.

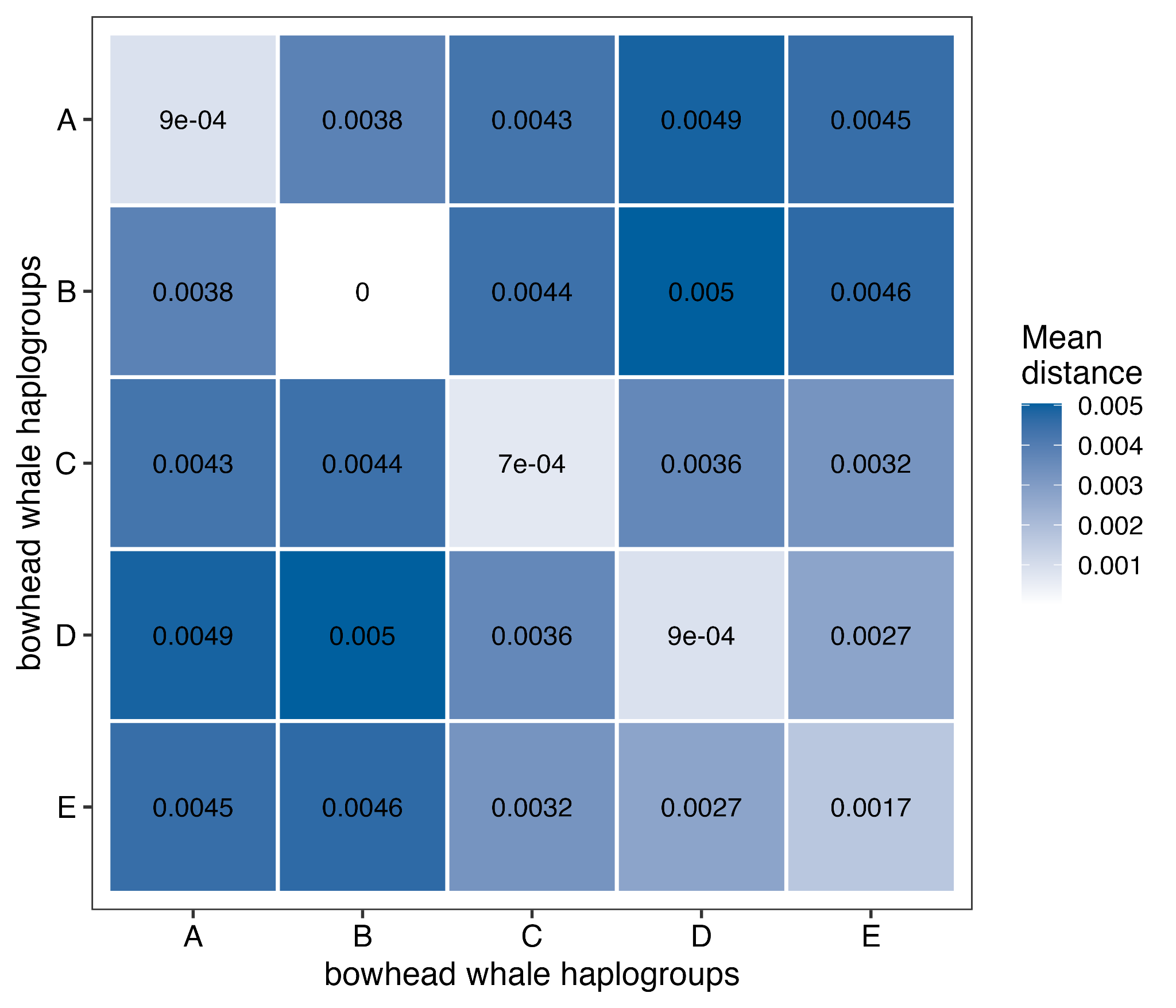

**Fig. S6 Mean genetic distance between bowhead whale mitochondrial haplogroups.** Values were calculated using the phylogenetic distances estimated with a *RAxML* maximum likelihood tree and therefore represent the phylogenetic diversity within and between haplogroups of the same species.

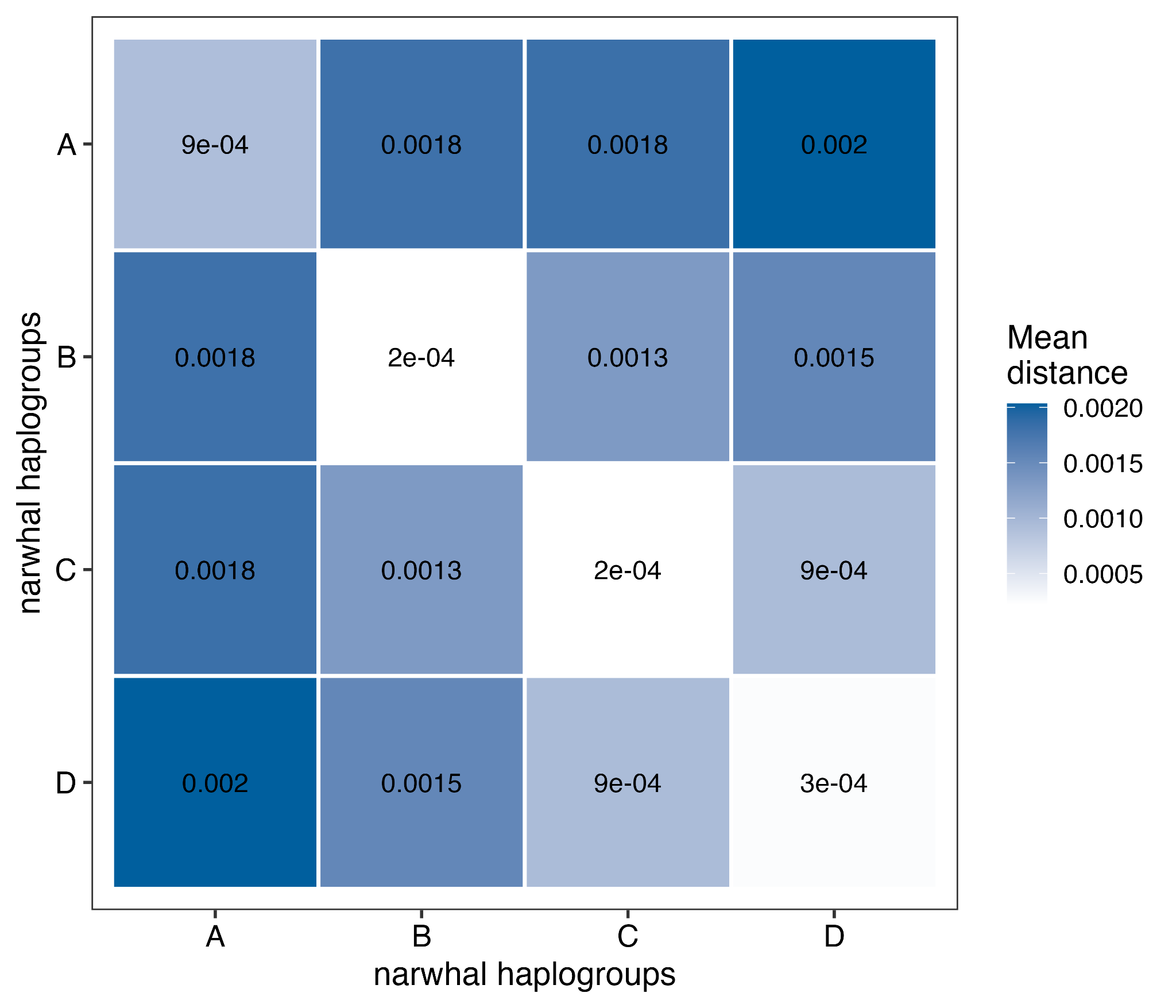

**Fig. S7 Mean genetic distance between narwhal mitochondrial haplogroups.** Values were calculated using the phylogenetic distances estimated with a *RAxML* maximum likelihood tree and therefore represent the phylogenetic diversity within and between haplogroups of the same species.

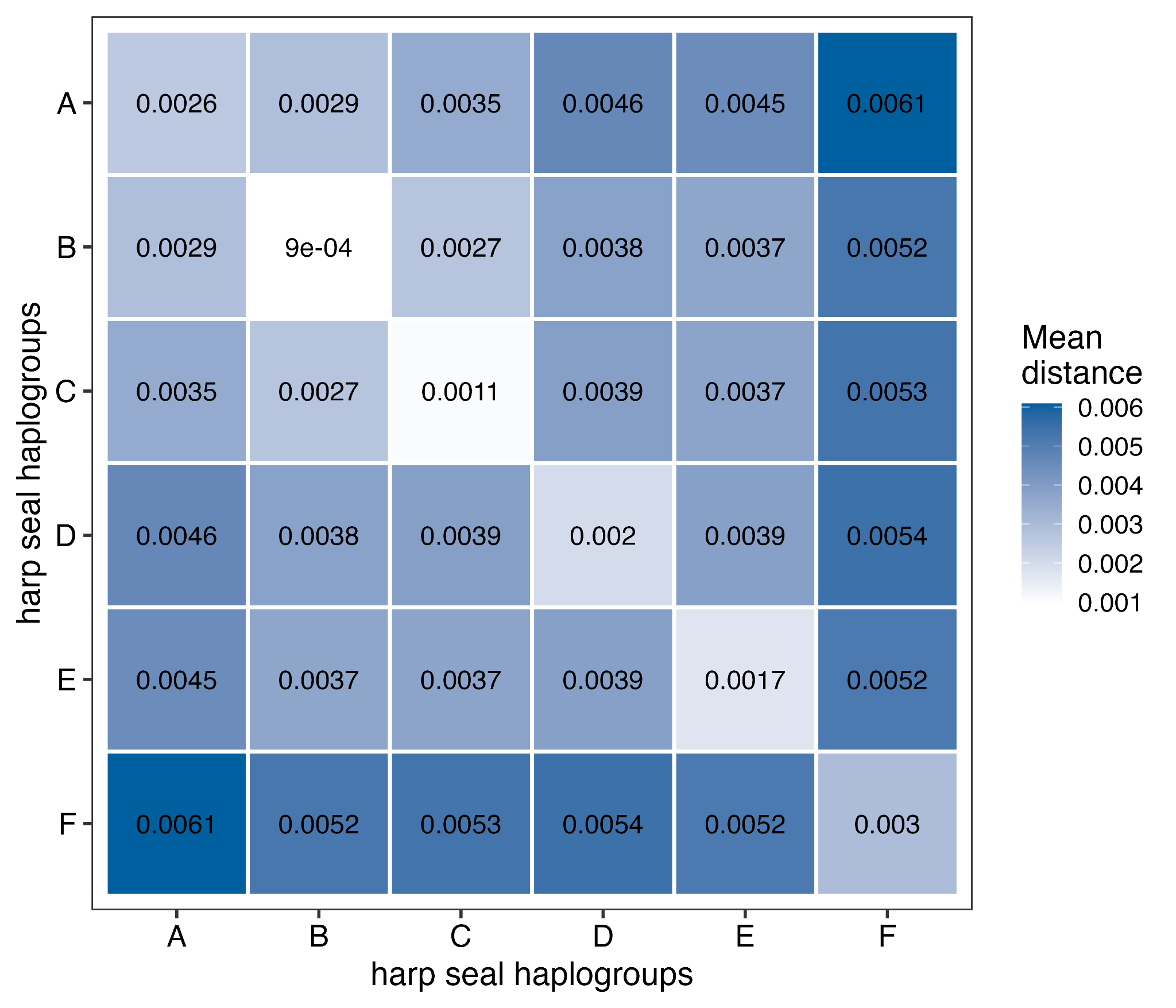

**Fig. S8 Mean genetic distances between harp seal mitochondrial haplogroups.** Values were calculated using the phylogenetic distances estimated with a *RAxML* maximum likelihood tree and therefore represent the phylogenetic diversity within and between haplogroups of the same species.
